# PCR protocols targeting the *Trypanosoma gambiense*-specific glycoprotein gene: tools to be used with caution

**DOI:** 10.64898/2026.11.27.768586

**Authors:** Adeline Ségard, Roger-Junior Eloiflin, Paola Juban, Bruno Bucheton, Jean-Mathieu Bart, Veerle Lejon, Sophie Ravel, Vincent Jamonneau

## Abstract

Chronic *gambiense* human African trypanosomiasis (gHAT) is caused by *Trypanosoma brucei gambiense* group 1 (*Tbg*1) parasite in West and Central Africa. Detectin*g Tbg*1 in human, animals and tsetse flies is key to achieving the goal of interrupting transmission by 2030. For over 20 years, various PCR protocols have been used to target the *Trypanosoma gambiense*-specific glycoprotein (TgsGP) gene for this purpose. We evaluated the sensitivity and specificity of these protocols for the first time under identical experimental conditions to improve the interpretation of TgsGP PCR based field surveys. Our study showed analytical sensitivities ranging from 10 to 10,000 parasites/mL, confirming that PCR protocols targeting single-copy genes such as TgsGP do not offer greater sensitivity than the most sensitive parasitological methods. Additionally, random amplifications were observed in *Trypanosoma* non-*Tbg*1 taxa samples, further questioning the specificity of existing TgsGP PCR protocols. We conclude that TgsGP PCR results should be interpreted with caution, as they may lead to an overestimation of the *Tbg*1 prevalence, particularly in studies that examine the existence of animal reservoirs. If hopes are now shifting towards new, more accurate technologies based on TgsGP detection, we particularly recommend the identification of new *Tbg*1 specific targets, and their careful evaluation for specific detection of *Tbg*1 in humans, animals and tsetse flies.

## Introduction

Human African trypanosomiasis (HAT), also known as sleeping sickness, is caused by a protozoan parasite belonging to the *Trypanozoon* subgenus. This parasite is transmitted to humans through the bite of a tsetse fly (*Glossina* spp.) (Lejon et al., 2025). This subgenus includes three morphologically indistinguishable *Trypanosoma brucei* subspecies, two of which are infectious to humans: *Trypanosoma brucei gambiense* (*Tbg*), which causes a chronic form of the disease in West and Central Africa (*gambiense* HAT or gHAT), and *Trypanosoma brucei rhodesiense* (*Tbr*), responsible for an acute form of the disease in East Africa. The third subspecies, *Trypanosoma brucei brucei* (*Tbb*), is found in domestic and wild animals and contributes to Animal African Trypanosomiasis (AAT), also known as Nagana (Hoare, 1972; Diall et al., 2017). In 2021-22, 94% of the HAT cases were caused by *Tbg* infection (Franco et al., 2024).

Since the 1980s, molecular markers have enabled the subdivision of *Tbg* into two groups (Tait et al., 1984; Gibson, 1986). Group 1 (*Tbg*1) is genetically homogeneous and invariably resistant to human serum whereas group 2 (*Tbg*2) includes all human-infective *T. brucei* trypanosomes isolated between 1959 and 2013 from West and Central Africa that do not fit genetically into *Tbg*1. *Tbg*2 is considered as a zoonotic form of HAT in West Africa, exhibiting variable resistance to human serum (Jamonneau et al., 2019). At a molecular level, *Tbg*1 differs from other *Tb* species, including *Tbg*2, in its expression of the *Trypanosoma gambiense*-specific glycoprotein (TgsGP, 1271 bp, Accession number FN555988), which is involved in the human serum resistance mechanism (Berberof et al., 2001; Gibson et al., 2010; Uzureau et al., 2013). TgsGP encodes a receptor-like glycoprotein expressed in the flagellar pocket of bloodstream form *Tbg*1 (Berberof et al., 2001). TgsGP is considered specific to *Tbg*1 and several PCR protocols have been developed to target its coding gene (Radwanska et al., 2002; Maina et al., 2007; Morrison et al., 2008; Gibson et al., 2010; Wagemans et al., 2011; Umeakuana et al., 2019; Compaoré et al., 2020; Geerts et al., 2022). In the context of the sharp decline in gHAT prevalence and aiming at the interruption of its transmission by 2030 (Franco et al., 2024), detection of the TgsGP gene is increasingly used in studies investigating potential *Tbg* reservoirs in asymptomatic humans, as well as in wild and domestic animals and tsetse flies (Büscher et al., 2018).

However, these PCRs targeting a single-copy gene have shown limited analytical sensitivity (Berberof et al., 2001; Radwanska et al., 2002), and their *Tbg*1 specificity has also been questioned, particularly when nested PCR is used to increase sensitivity (Cunningham et al., 2020; Traoré et al., 2021). A TgsGP-like gene (Tb10.v4.0178), sharing 82% identity with TgsGP in *Tbb* (Felu et al., 2007; Gibson et al., 2010), could also cause non-*Tbg*1 specific amplification.

The aim of our study was to assess, under identical experimental conditions, the analytical sensitivity and the specificity of published TgsGP based PCR protocols developed for the diagnosis of *Tbg*1 to provide new insights for the interpretation of field surveys using these PCRs.

## Material and methods

### Ethics statement

Animal experiments for this study were carried out at UMR INTERTRYP and were approved by the Regional Ethics Committee CEEA-LR36 for Animal Experimentation as part of the project APAFIS #34149, and authorized by the French Ministry for Higher Education and Research.

### Trypanosoma species and strains

For this study, twelve bloodstream-form strains of *Trypanosoma* subspecies, were selected from the UMR INTERTRYP cryobank (CIRAD Montpellier, France): two *Tbg*1, three *Tbg*2, six *Tbb* and one *T. congolense* savannah type (*Tcs*) (Table 1). All of these strains have been genetically characterized and published, except for strain 40/1, isolated from a human in Côte d’Ivoire in 2000 (Koffi et al., 2007), which was characterized as *Tbg*1 using microsatellite primers (Supplementary material 1).

**Table 1.** List of the *Trypanosoma* species and strains used in this study.

| **Strain** | **Species** | **Host** | **Country** | **Year** | **Reference** |
|---|---|---|---|---|---|
| 40/1 | *Tbg*1 | Human | Côte d’Ivoire | 2000 | Unpublished data |
| MBONR1 | *Tbg*1 | Human | Guinea | 2009 | Kaboré et al., 2018 |
| ABBA | *Tbg*2 | Human | Côte d’Ivoire | 1983 | Hide et al., 1990 |
| LIGO | *Tbg*2 | Human | Côte d’Ivoire | 1984 | Hide et al., 1990 |
| TH126 78E | *Tbg*2 | Human | Côte d’Ivoire | 1978 | Mehlitz et al., 1982 |
| DC8 | *Tbb* | Pig | Côte d’Ivoire | 2001 | Jamonneau et al., 2004 |
| DC9 | *Tbb* | Pig | Côte d’Ivoire | 2001 | Jamonneau et al., 2004 |
| FAR80* | *Tbb* | Cattle | Burkina Faso | 1980 | Duvallet, 1984 |
| SIDERADOUGOU | *Tbb* | Cattle | Burkina Faso | 1996 | Geiger et al., 2007 |
| TSW53 | *Tbb* | Pig | Côte d’Ivoire | 1982 | Godfrey et al., 1990 |
| EATRO1125 | *Tbb* | Bushbuck | Uganda | 1966 | Hide et al., 1990 |
| E325 (EATRO325) | *Tcs* | *G. pallidipes* | Uganda | 1962 | Uilenberg et al., 1973 |

**\*** Farakoba/80/CRTA/1
*Trypanosoma brucei gambiense* group 1 (*Tbg*1), *Trypanosoma brucei gambiense* group 2 (*Tbg*2), *Trypanosoma brucei brucei* (*Tbb*) and *Trypanosoma congolense* savannah type (*Tcs*), *Glossina* (*G*)

### Experimental sampling

A cryostabilate of each strain was thawed, and 0.25 mL injected intraperitoneally into Balb/c mice (Charles River Laboratory, St Germain Nuelles, France), which were 24 hours prior to infection immunosuppressed by an intraperitoneal injection of 0.15 mL of cyclophosphamide (Endoxan 300 mg/kg, Baxter). Parasitaemia was monitored daily by tail blood sampling, using the rapid matching method (Herbert & Lumsden, 1976). Once parasitaemia reached 64 x 10^6^ parasites/mL, the exact concentration was determined using a Quick-Read Precision Cell slide (Globe scientific, Mahwah, New Jersey, USA). Five serial dilutions ranging from 10,000 to 1 parasite/mL (p/mL) were made from the blood of mice infected with each of the twelve parasite strains in fresh bovine blood, resulting in 60 samples.

### DNA extraction

DNA extractions were performed on 0.5 mL of each of the 60 samples using DNeasy® Blood and Tissue kit (Qiagen, Valencia, CA, USA). A preliminary step consisted in red blood cell lysis, by adding 0.5 mL of sterile water, followed by 10-second vortex agitation every two minutes for 10 minutes, and finally centrifugation for three minutes at 6000 rpm (Koffi et al., 2006). The supernatant was then removed, and the pellet containing the trypanosomes was resuspended in 200 µL of PBS and 20 µL of proteinase K, after which the extraction proceeded according to the manufacturer’s instructions. Elution was performed using 0.1 mL of sterile water. For the negative extraction controls, 0.5 mL PBS and 0.5 mL fresh bovine blood also underwent DNA extraction. Assuming an extraction yield of 100% and given that DNA was extracted from 0.5 mL of each dilution and eluted in 0.1 mL, 1 µL of DNA theoretically corresponds to 50, 5, 0.5, 0.05 and 0.005 parasites for the 10,000 p/mL, 1,000 p/mL, 100 p/mL, 10 p/mL and 1 p/mL dilutions, respectively.

### PCR protocols targeting TgsGP for diagnosis

Seven original protocols targeting the TgsGP gene developed for *Tbg*1 diagnosis purposes were identified in the literature (named protocols A to G in Table 2). The corresponding primer locations in the TgsGP sequence are shown in Figure 1. The first primer pair, Tg19-F/Tg19-R, was designed in 2002 (Radwanska et al., 2002), and is located in the 3’ region of the TgsGP gene. This protocol consisted of a single-round PCR (protocol A) or a second PCR using the same primers on the products obtained in the first PCR to increase the detection limit (protocol B). A single-round PCR was also developed using the Tg19 primers with an annealing temperature of 50°C and 30 cycles (63°C and 45 cycles in protocol A) (Umeakuana et al., 2019) (protocol F). Two nested PCRs were developed to improve sensitivity, always involving the Tg19 primers. One of these consisted of a first-round PCR with new primers designed outside the sequence amplified by the Tg19 primers (TbsGP-outer-s / TbsGP-outer-as) and a nested PCR using the Tg19 primers (Maina et al., 2007) (protocol C). The second consisted of a first-round PCR using the Tg19 primer pair, followed by a second nested PCR using the TgsGPsense2 / TsgGPantisense2 primers, which are located within the sequence amplified by Tg19 primers (Morrison et al., 2008) (protocol D).

**Table 2.**
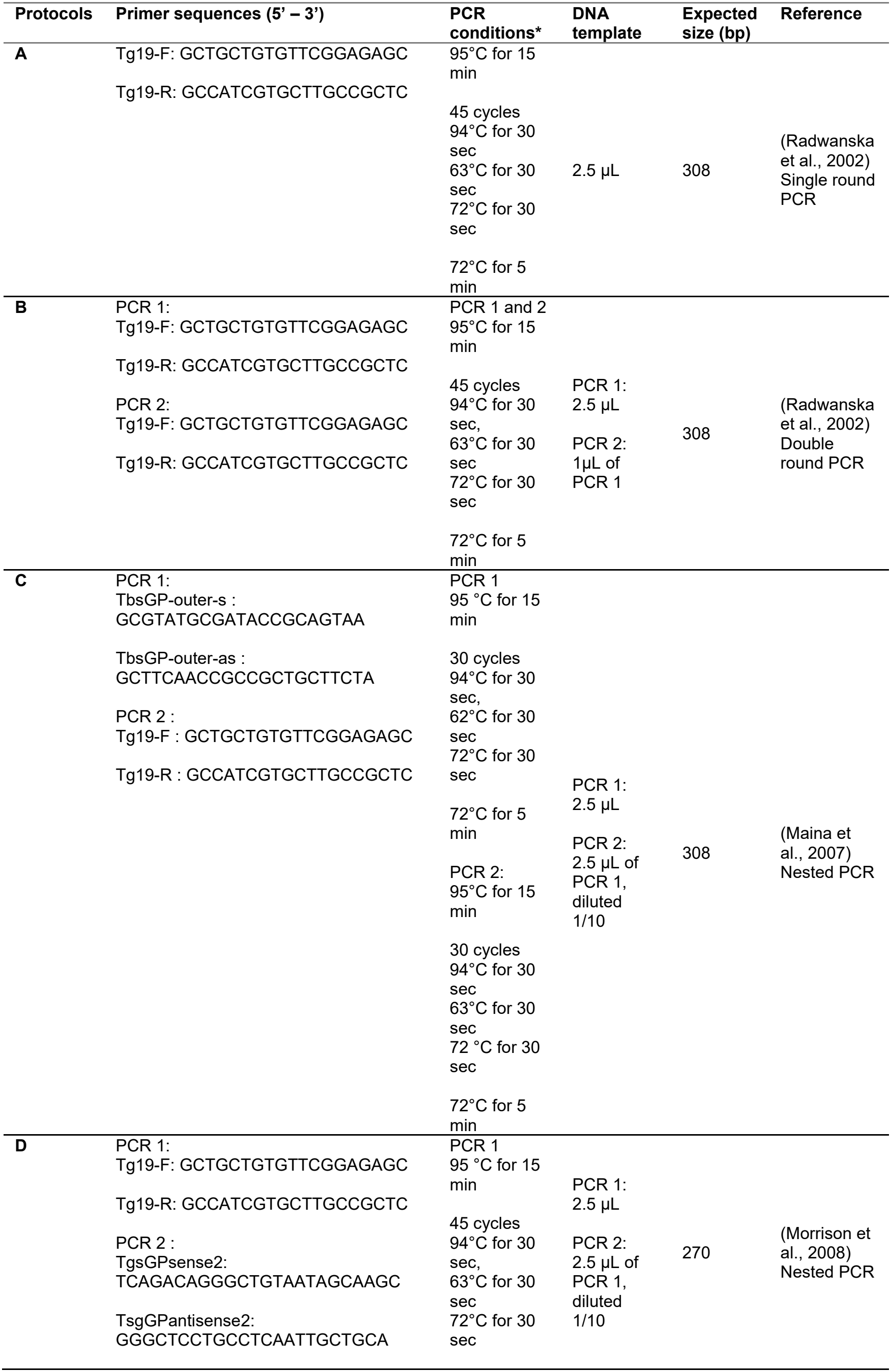
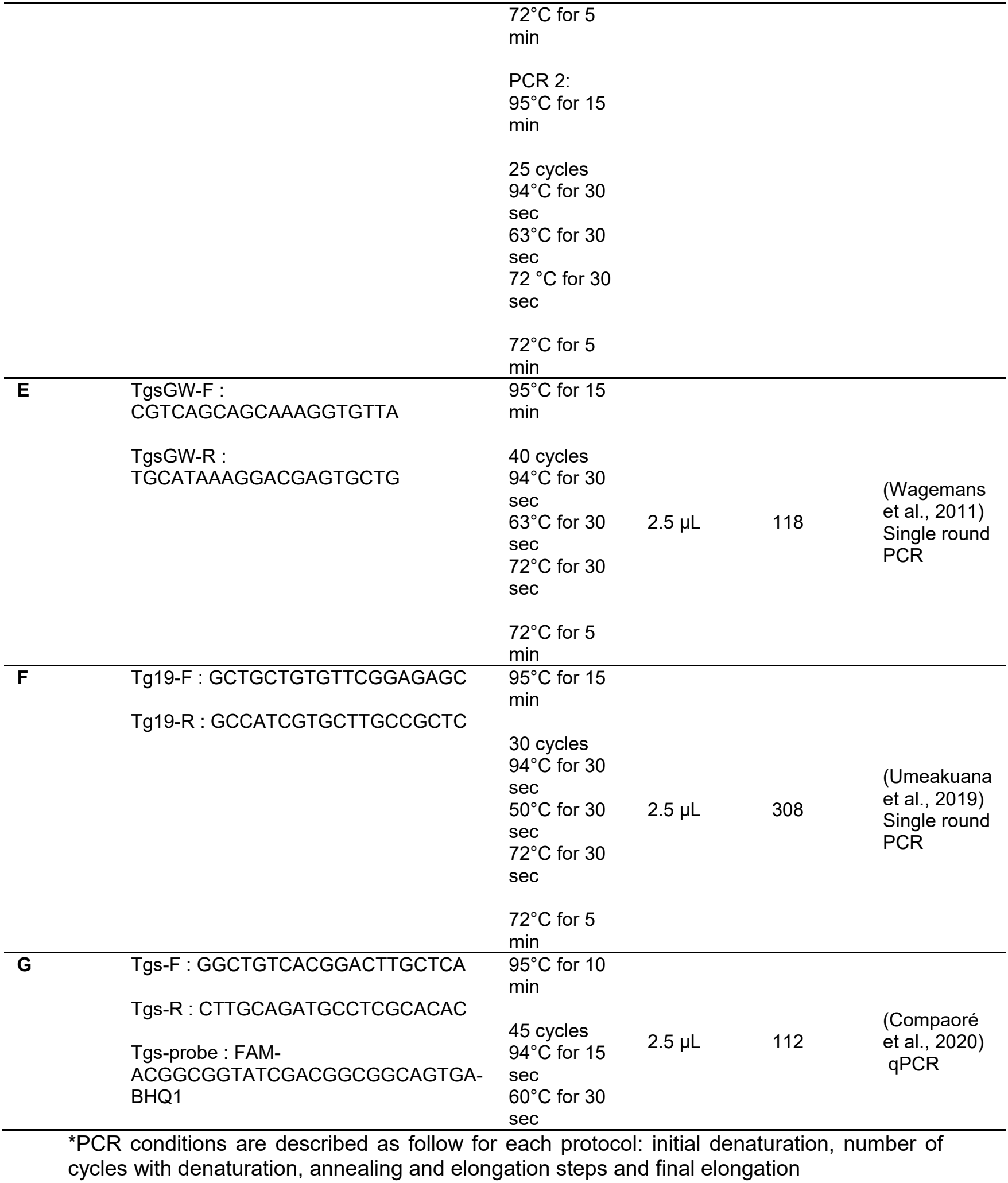
PCR protocols, specific primers and operating conditions used in this study.

**Figure 1.**
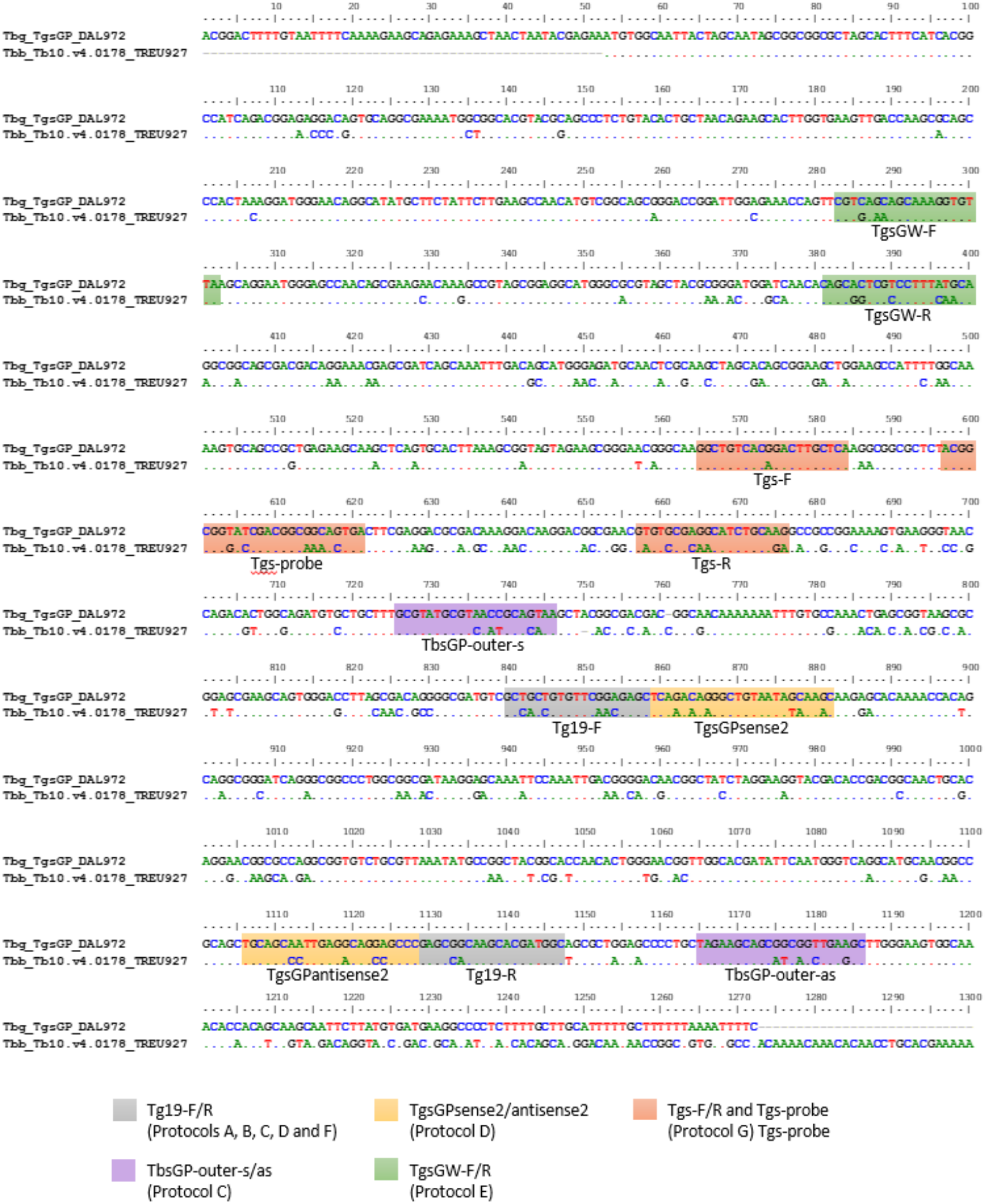
Location of the primers on the *Trypanosoma brucei gambiense* TgsGP gene sequence, and alignment with the *Trypanosoma brucei brucei* Tb10.v4.0178 sequence The TgsGP sequence is from the DAL 972 *Trypanosoma brucei gambiense* (Dukes et al., 1992). The Tb10.v4.0178 sequence is from the TREU 927 *Trypanosoma brucei brucei* (Turner et al., 1990). Color legend indicates forward (F, s or sense2), reverse (R, as or antisense2) primers and probe for the different protocols. The Tb10.v4.0178 sequence is aligned with the TgsGP sequence to allow for comparison between the two sequences.

Another set of primers were also designed for use in a single-round PCR in the TgsGP 5’ region: TgsGW-F / TgsGW-R (Wagemans et al., 2011) (protocol E). A qPCR was also developed with primers located in the 5’ region of the TgsGP gene: Tgs-F / Tgs-R / Tgs-probe (Compaoré et al., 2020) (protocol G). Of the seven protocols identified, three are single-round PCRs (protocols A, E and F), one is a double-round PCR (protocol B), two are nested PCRs (protocols C and D), and one is a qPCR (protocol G).

### Evaluation of PCR protocols targeting TgsGP

All samples (five dilutions / 12 strains) were processed using each protocol. If the number of PCR cycles and annealing temperature described in the corresponding references were respected, the protocols were harmonized in terms of the amplification conditions (i.e. the conditions developed in the laboratory and routinely used with the master mix used) and the DNA template. We assume that these slight modifications may have impacted performance, but they were necessary to optimize the comparison between protocols.

The PCR conditions used in this study are given in Table 2. Amplifications were performed in a final volume of 25 µL, with 1X HotStarTaq® Master Mix (Qiagen, Valencia, CA, USA), 0.8 µM of each primer, and 2.5 µL of the initial DNA template, and run on an Eppendorf Mastercycler® nexus. qPCR (protocol G) was carried out in a final volume of 10 µL with 1X PerfeCTa® qPCR ToughMix® (Quantabio, Beverly, Massachusetts, USA), 0.2 µM of both primers and the probe, and 2.5 µL of DNA template, and run on a Stratagene Mx3005P thermocycler.

All PCRs were run in triplicate to test the reproducibility. For each PCR run, the following were added: a negative PCR control (H_2_O), two negative extraction controls (PBS and fresh bovine blood), and two positive PCR controls. The positive controls were DNA from purified *Tbg*1 strains: JUA (Tait et al., 1984; Stevens et al., 1992) and B4F303 (Koffi et al., 2007), at a concentration of 1 ng/µL. The amplification results were visualized by loading 7 µL of the PCR product on 2% agarose gels after one hour of migration at 100 V, then visualized under UV light. PCR results were considered positive if an amplification band at the expected size was present (Table 2). For qPCR (protocol G), the positivity threshold was defined as Cq<40, as previously described (Compaoré et al., 2020).

For the two *Tbg*1 strains, one positive replicate at a concentration of 10,000 p/mL for each protocol was purified using a QIAquick® PCR Purification Kit (Qiagen, Valencia, CA, USA) and sent for Sanger sequencing (Eurofins genomics, Germany), on the assumption that the other dilutions would produce identical result. All PCR replicates positive for the *Tbg*2, *Tbb* and *Tcs* strain, regardless of protocol or dilution, were also purified and sent for Sanger sequencing. The resulting sequences were first analyzed using nucleotide BLAST on the NCBI website and then aligned with the TgsGP target gene from the *Tbg*1 DAL 972 strain (Dukes et al., 1992; Gibson et al., 2010) using BioEdit software, to test for identity (Hall, 2011).

The analytical sensitivity (ability of a protocol to give a positive result with the two *Tbg*1 strains) was assessed comparing the detection limit of each protocol and the specificity was determined regarding the ability of a protocol to give a negative result with the 10 non-*Tbg*1 strains.

### Statistical analysis

Data generated by PCR protocols were coded as 0 for negative results and as 1 for positive results. As all experiments were performed in triplicate, the results of one test varied from 0 to 3. These data did not follow a normal distribution (Shapiro-Wilk test) and the heterogeneity of variance was not respected. Therefore, the impact of each PCR protocol on obtaining positive replicates was assessed using the Kruskal-Wallis test. Dunn’s multiple comparisons test was then used to compare the means of the positive replicates between the protocols. All statistical analyses were performed using GraphPad Prism software version 10 for Windows (GraphPad Software, San Diego, California USA, www.graphpad.com).

## Results

All negative controls (water, PBS and bovine blood) returned negative results for all the PCR protocols. All PCRs performed on the DNA extracted from purified trypanosomes of the two *Tbg*1 reference strains, which were used as positive controls, produced positive results. Details of the PCR results for the seven protocols, performed in triplicates, with the 12 *Trypanosoma* strains and the five dilutions (1,260 results), are shown in Supplementary material 2. These results are summarized in Figure 2.

**Figure 2.**
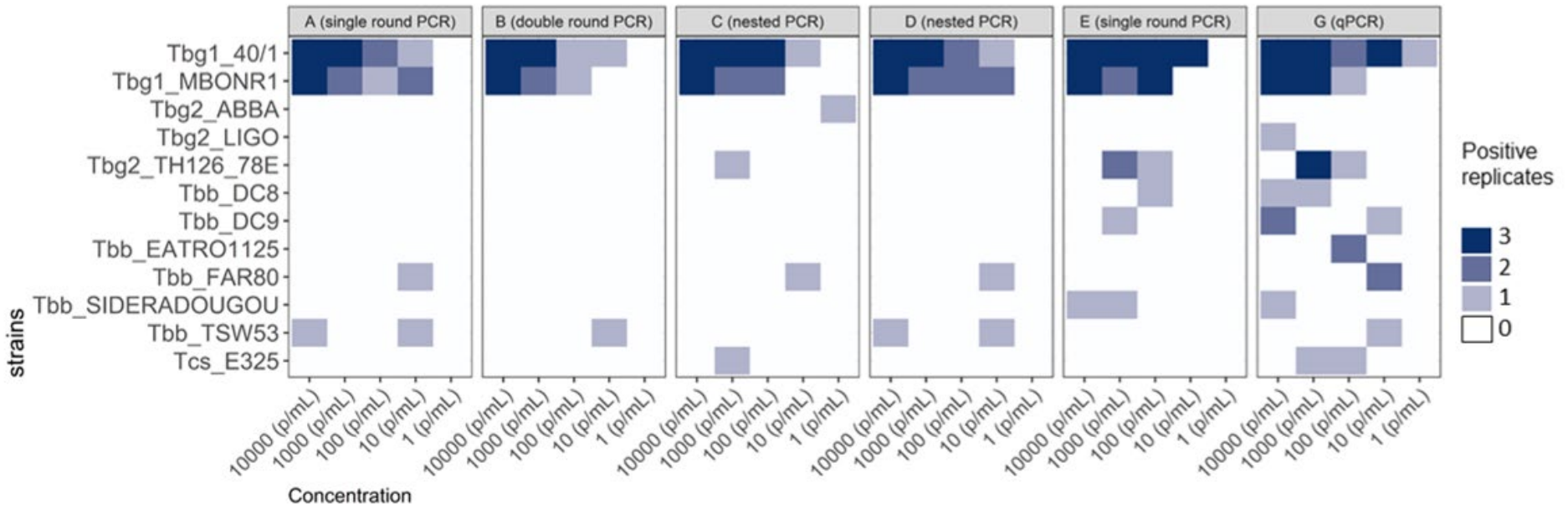
Results of the TgsGP PCR on Trypanosoma reference strains PCR protocols A to G were run on DNA extracted from dilutions of 10,000 to 1 parasite/mL (p/mL) for the *Tbg*1 (40/1, MBONR1), *Tbg*2 (ABBA, LIGO, TH126_78E), *Tbb* (DC8, DC9, EATRO1125, FAR80, SIDERADOUGOU and TSW53) and *Tcs* (E325) strains. Each PCR was run in triplicate on each dilution. A dark blue square indicates that all 3 replicates were positive, a medium blue square indicates that 2 replicates were positive, a light blue square indicates that only one replicate was positive and the absence of square indicates that the three replicates were negative.

With protocol F, some bands appeared on the gel including with the bovine DNA used as a negative control, but not at the expected size (Supplementary material 3A). As no positive PCR results were observed regardless of the strain or the dilution, this protocol was excluded below from further analysis.

### Analytical sensitivity of PCR protocols

The analytical sensitivity of the protocols was analyzed for the two *Tbg*1 strains. Positive results were observed for the 6 remaining protocols with the three replicates and both strains at 10,000 p/mL (36 out of 36 replicates tested were positive) (Figure 2). A progressive decrease in the overall number of positive PCR replicates was then observed according to dilution (Supplementary material 3B and 3C). At 1,000 p/mL, 86.1% of the replicates (31 out of 36) were positive, with one replicate being negative with the MBONR1 strain in five protocols. At 100 p/mL and 10 p/mL, 63.9% replicates (23/36) and 38.9% (14/36) were positive, respectively. At 1 p/mL, only one replicate was positive for the 40/1 strain with protocol G.

The detection limit was variable depending on the strain and the protocol. With a detection threshold of three positive results out of three replicates, the detection limit with MBONR1 ranged from 10,000 p/ml (protocols A, B, C, D and E) to 1,000 p/ml (protocol G) while for 40/1 it ranged from 1,000 p/ml (protocols A, B, D and G) to 100 p/ml (protocol C) and even 10 p/ml (protocol E). Considering a detection threshold of at least one positive result out of three replicates, the detection limit with MBONR1 ranged from 100 p/ml (protocols B, C, E, G) to 10 p/ml (protocols A and D) while for 40/1 it ranged from 10 p/ml (protocols A, B, C, D and E) to 1 p/ml (protocol G).

The sequences obtained from the positive-PCR replicates of the amplicons sequenced from the *Tbg*1 strains exhibited a coverage ranging from 91% to 100% and an identity of 94 to 100% with the reference TgsGP sequence (Table 3 and Supplementary material 4A). Details of the alignments are given in Supplementary material 5.

**Table 3.** PCR positive results, results for the sequenced replicates (coverage and identity) and number of unreadable replicates for all protocols.

| *Tbg*1 strains: 40/1 and MBONR1 (10,000 p/mL) |  |  |  |  |  |  |
| **Protocol** | **Positives replicates** | **Sequenced replicates** | **Readable replicates** | **% coverage** | **% identity** | **Unreadable replicates** |
|---|---|---|---|---|---|---|
| **A** | 6 | 2 | 2 | 100 | 100 | 0 |
| **B** | 6 | 2 | 2 | 100 | 100 | 0 |
| **C** | 6 | 2 | 2 | 100 | 100 | 0 |
| **D** | 6 | 2 | 2 | 91-92 | 99 | 0 |
| **E** | 6 | 4 | 2 | 100 | 94-100 | 2 |
| **G** | 6 | 4 | 2 | 100 | 100 | 2 |
| all non-*Tbg*1 strains: *Tbg*2, *Tbb* and *Tcs* (all dilutions combined) |  |  |  |  |  |  |
| **Protocol** | **Positives replicates** | **Sequenced replicates** | **Readable replicates** | **% coverage** | **% identity** | **Unreadable replicates** |
| **A** | 3 | 3 | 3 | 78-100 | 100 | 0 |
| **B** | 1 | 1 | 0 | 0 | 0 | 1 |
| **C** | 4 | 4 | 2 | 100 | 100 | 2 |
| **D** | 3 | 3 | 2 | 65-96 | 82-93 | 1 |
| **E** | 7 | 3 | 3 | 100 | 99-100 | 0 |
| **G** | 18 | 18 | 1 | 100 | 84 | 17 |

### Specificity of PCR protocols

We analyzed the results obtained with the *Tbg*2, *Tbb* and *Tcs* strains (ten strains). All protocols gave at least one positive replicate for at least one strain/dilution combination (Figure 2 and Supplementary material 3C and 3D). From the 900 PCRs performed, thirty-six (4%) showed positive results:1 for protocol B; 3 for protocols A and D; 4 for protocol C; 7 for protocol E and 18 for protocol G. Protocol G produced significantly more positive replicates than all the other protocols except protocol E (Supplementary material 6).

All PCR-positive replicates from non-*Tbg*1 strains were sequenced. Unfortunately, the quality and quantity obtained after the purification step of four amplicons from protocol E (*Tbg*2_TH126_78E at 1,000 and 100 p/mL; *Tbb*_DC9 at 1,000 p/mL and *Tbb*_SIDERADOUGOU at 1,000 p/mL) were not sufficient for sequencing (Table 3). Out of the thirty-two PCR products send for sequencing, twenty-one displayed multiple or overlapping sequences, making them unreadable. This occurred with four amplicons (*Tbb*_TSW53 at 10 p/mL for protocol B; *Tbg*2_ABBA at 1 p/mL and *Tcs*_E325 at 1,000 p/mL for protocol C; *Tbb*_TSW53 at 10,000 p/mL for protocol D), as well as with seventeen non-*Tbg*1 amplicons obtained with protocol G.

Of the eleven readable sequences, eight showed a 99-100% identity with the DAL 972 reference sequence (three, two and three for protocol A, C and E respectively). For the other protocols sequence identity ranged from 82 to 93%. Eight of these sequences exhibit 100% coverage, while the remaining three have 65-96% (Table 3 and Supplementary material 4B). Identity and coverage issues are illustrated by the alignments of the sequences given in Supplementary material 5. They were particularly evident for strain TSW53 (10 p/mL) with protocol D, which exhibited 65% coverage and 82% identity.

## Discussion

HAT has been targeted by the World Health Organization (WHO) for elimination of transmission by 2030 (Franco et al., 2024). Until now, the detection of the trypanosome by a parasitological test is still required before gHAT treatment is administered (World Health Organization, 2013). However, the development of an effective, safe, easy-to-use drug, acoziborole, opens the possibility of treating subjects without parasitological confirmation. Given the availability of simple and accurate screening tests, this makes a ‘screen-and-treat’ strategy a realistic approach to accelerating elimination of transmission (Kumeso et al., 2023; Priotto et al., 2023; Nicco et al., 2025). In this new context, the molecular diagnosis of gHAT using reference laboratory tests will become increasingly important for monitoring the elimination process (N’Djetchi et al., 2024). PCRs targeting the TgsGP gene are increasingly used for this purpose, but also for investigating the epidemiological role of animals representing potential *Tbg* reservoirs that could compromise the elimination of transmission (Büscher et al., 2018). In the present study, we evaluated for the first time, under identical experimental conditions, the analytical sensitivity and specificity of all published PCR protocols targeting the TgsGP gene and developed for diagnostic purposes.

In gHAT, blood parasitaemia fluctuates and may fall below the 10-100 p/mL detection limit observed with the mini Anion Exchange Centrifugation Technique (mAECT), which is the most sensitive, field-adapted test for parasitological gHAT diagnosis (Camara et al., 2010). Similarly, low parasitemias can be observed in wild and domestic animals harboring *Tbg*1 (Mehlitz and Molyneux, 2019). Therefore, sensitivity is a key performance criterion for *Tbg*1 detection, and DNA-based molecular tests have been developed primarily to improve it. Results obtained with the two *Tbg*1 strains showed a logical decrease in sensitivity as dilution increases. The protocols provided analytical sensitivities of around 100 to 10,000 p/ml, which corresponds to the use of 1.25 to 125 parasites in the PCR reaction. The better sensitivity observed with one of the two strains may be due to a slightly higher starting dilution or a stronger reactivity of the TgsGP sequence with the primers of the different protocols. Surprisingly, the sensitivity was not improved using double round, nested or quantitative PCR. We therefore confirmed that PCRs targeting a single-copy gene such as TgsGP, do not provide greater sensitivity than the most efficient parasitological methods (Camara et al., 2010), as demonstrated also by a recent study evaluating several PCR protocols used for *Tbg* diagnosis, including the TgsGP PCR (Ilboudo et al., 2025). Parasitological and PCR methods complement each other in the control of gHAT. The former are recommended for diagnosis in the field, which informs therapeutic decisions, while the latter are better adapted for remote testing and monitoring progress towards elimination in real time.

Our results confirm that increasing the number of replicates is an effective way to improve analytical sensitivity when targeting TgsGP by maximizing the likelihood of detecting parasite DNA. With three replicates, considering one replicate positive sufficient as a positive PCR result, increases the detection limit by a factor 10 to 100. A previous study has already shown that increasing the number of replicates increases the chance of detecting small amounts of trypanosome DNA (Koffi et al., 2006). Another way to improve analytical sensitivity of TgsGP detection is to develop new technologies. Unfortunately, the recent progresses with the Specific High sensitivity Enzymatic Reporter unlocking (SHERLOCK) (Sima et al., 2022) and Real Time qPCR (N’Djetchi et al., 2024) do not seem to increase TgsGP detection sensitivity sufficiently for gHAT diagnosis, and further improvement and comparative evaluation are needed (N’Djetchi et al., 2024). New qPCR primers targeting TgsGP have recently been described (Geerts et al., 2022), but have never been evaluated for diagnostic purposes. Alternatively, novel *Tbg*1 specific multicopy sequences could be targeted, such as the *Tbg*1 specific mitochondrial minicircle genes (Geerts et al., 2022).

Surprisingly, no amplification was observed for any of the *Tbg*1 samples tested using protocol F (Umeakuana et al., 2019), despite positive results obtained using DNA extracted from the two positive controls. The only differences between protocols A and F are the annealing temperature (50°C instead of 63°C) and the number of cycles (30 instead of 45). These PCR conditions do not appear to be restrictive enough to prevent non-specific amplification, including bovine samples. The authors, who used the same protocol on DNA extracted using Chelex from dry blood spots collected from dogs in Nigeria, did not encounter this problem and detected two positive dogs out of nineteen (Umeakuana et al., 2019). However, no sequencing of the amplicon was performed in this study. Therefore, this protocol, which uses a low annealing temperature and a small number of cycles, should be used with caution depending on the nature of the sample to be tested.

As trypanosomes cannot be distinguished based on their morphology, molecular tools appear essential to differentiate *Tbg*1 from the other *Tbb* species, as demonstrated in studies on animals (Büscher et al., 2018). The discovery of TgsGP has made a significant advance in this regard. In our study, 4 % of the PCR reactions performed on the *Tbg*2, *Tbb* and *Tcs* strains displayed positive results, with no significant difference observed between taxa and strains. Most produced unreadable sequences (21/32), likely due to non-specific reactions. However, eight PCR products generated with protocols A, C and E displayed 99-100% sequence identity with the published TgsGP sequence (Accession number FN555988). For all other protocols, positive PCR products had lower sequence identities (82-93%) and were associated with lower sequencing quality, likely due to inaccurate base-calling (Supplementary material 5). In other studies, the non-specific positive results observed with TgsGP PCR were explained by the presence of TgsGP-like genes identified in certain *Tbb, Tbr* and *Tbg*2 isolates (Radwanska et al., 2002; Felu et al., 2007). These TgsGP-like genes are highly similar to the Tb10.v4.0178 gene whose sequence is shown in Figure 1, which encodes a variant surface glycoprotein (VSG) found in certain *Tbb* strains and may be the ancestral gene from which TgsGP evolved (Felu et al., 2007; Gibson et al., 2010). The 5’ region of TgsGP is highly similar to the Tb10.v4.0178 sequence, whereas the 3’ region is more differentiated, thus some *Tbb* strains containing the Tb10.v4.0178 sequence could produce PCR-positive results with primers designed on the 5’ region of the TgsGP gene (Gibson et al., 2010). The similarity of the sequences to the primer binding sites (Figure 1) could increase the probability of non-specific hybridisation in non-*Tbg*1 strains, which could explain the random and rare positive results observed in these strains. While we are unable to assess this risk, it is essential to take it into account when interpreting such results that are also likely to be strain-dependent. The Tb10.v4.0178 sequence does not appear to be present in the *Tbb* reference strains used in our study; otherwise, more PCR-positive results would have been observed using protocols based on primers designed on the 5’ region of TgsGP, such as protocols E and G. However, we cannot exclude the presence of other similar sequences in *Tbb* and *Tbg*2 strains that could be responsible for non-specific amplification, regardless of the protocol used.

Our results show that protocol G produced more PCR-positive results for non-*Tbg*1 strains than the other protocols. The threshold used to select positive results (Cq<40) for this qPCR was previously established in a study focusing on the *Tbg* diagnosis in human samples, paying particular attention to sensitivity (Compaoré et al., 2020), and was probably overvalued. In the present study, this threshold did not seem suitable for discriminating between *Tbg*1 and other taxa. Using a Cq≤35 threshold, the sensitivity remained high detecting *Tbg*1 samples until 100 p/mL and specificity improved, as only one non-*Tbg*1 replicate was positive as compared to the 18 replicates positives with Cq<40 threshold (Supplementary material 2).

The use of TgsGP-based protocols is also compromised in studies on potential animal reservoirs of *Tbg*1. Its low analytical sensitivity makes it difficult to detect *Tbg*1 in animals that are often infected with multiple taxa or strains of trypanosomes in areas with high transmission rates, as has recently been observed in various epidemiological contexts in different countries, including Chad, Côte d’Ivoire, Gabon, and Cameroon (Vourchakbé et al., 2020a; Vourchakbé et al., 2020b; Traoré et al., 2021; Boundenga et al., 2022; Magang et al., 2023; Boundenga et al., 2026). In such contexts, uncertainty about specificity is a major barrier to the use of these TgsGP PCR protocols, which are nevertheless increasingly applied to claim the presence of *Tbg* in certain animals, including studies based solely on molecular methods without parasitological investigation. Some recent results are indeed surprising. For example, in chronological order of publication: (i) *Tbg* was described in domestic and wild animals using protocol D in gHAT foci in Equatorial Guinea (Cordon-Obras et al., 2009; Cordon-Obras et al., 2015), where no or very few gHAT cases were reported; (ii) *Tbg* was described in dogs (2/19) using protocol F in the Nsukka area of Nigeria (Umeakuana et al., 2019), where no cases of gHAT have been identified for the past 50 years; (iii) *Tbg* was described in pigs, dogs, goats, sheep, horses and donkeys using protocol D in gHAT foci in southern Chad (Vourchakbé et al., 2020a; Vourchakbé et al., 2020b), where no or very few gHAT cases were reported, and tsetse densities had been significantly reduced by a vector control campaign (Mahamat et al., 2017); (iv) *Tbg* was described in pigs using protocols A and B in the historical HAT foci of Vavoua in Côte d’Ivoire, with a 50% prevalence in isolated strains that is inconsistent with the very low prevalence observed in humans (Traoré et al., 2021); (v) *Tbg* was described in dogs and sheep using protocol D in gHAT foci in Gabon, with a 9% prevalence in the Ogooué-maritime province (Port-Gentil) (Boundenga et al., 2022), where no gHAT cases have been detected between 2015 and 2023; (vi) *Tbg* was described using protocol D in a mangabey in the same province of Gabon, but also in a blue duiker in the Ogooué-Ivindo province (Boundenga et al., 2026), where no gHAT cases have been detected for several decades.

Such questions also arise from the detection of *Tbg* in a single tsetse fly on Bioko Island in Equatorial Guinea (Cordon-Obras et al., 2010), where the elimination of gHAT transmission had been declared several years earlier (Simarro et al., 2006). A recent study conducted in an area of very low gHAT prevalence in Uganda found that the TgsGP primers (protocol A) may cross-react with DNA from an “unidentified source”, after sequencing the DNA products obtained from tsetse flies (Cunningham et al., 2020).

The present study has a number of limitations. Firstly, we acknowledge that some PCR reaction conditions were modified slightly compared to those described in the original publications, in order to suit our laboratory conditions. It cannot be ruled out that these changes may have affected analytical sensitivity and/or specificity. However, the number of cycles and annealing temperature were respected and the amount of DNA used for each reaction was standardised to optimize comparisons between protocols.

Moreover, as the hypothesis of the presence of a randomly amplified TgsGP sequence in *Tbg*2 or *Tbb* strains seems unlikely, we cannot entirely exclude that positive reactions obtained with non-*Tbg*1 strains could be due to random contamination by small quantities of the *Tbg*1 sequence in the DNA samples. It cannot be excluded that the contaminations may also come from the isolation stages or cultures of these strains, which are often used as references in different laboratories. Such contaminations may have occurred during the extraction and PCR steps, despite the optimal conditions of our molecular biology platform, where the steps of sample preparation, DNA extraction, PCR mix preparation, amplification, and visualization of the results are carried out in separate rooms. Such contamination may occur in all laboratories that routinely work with *Tbg* DNA, particularly when nested, double or qPCR are used to increase sensitivity, even if all experiments are validated by negative controls.

## Conclusion

In conclusion, our objective was to provide new insights for the interpretation of field surveys based on existing TgsGP PCRs developed for *Tbg*1 and hence to avoid introducing bias when adapting control strategies and diagnosis algorithms or monitoring progress toward the sustainable elimination of gHAT. However, our study confirms that PCR protocols based on the single-copy TgsGP gene have limited diagnostic sensitivity and that positive PCR results for this gene must be interpreted with caution. It is crucial to avoid overestimating the prevalence of *Tbg*1, particularly in animal studies as the presence of *Tbg*1 in animals must be addressed in the dossiers that countries submit to the WHO for the validation of gHAT elimination as a public health problem and the verification of transmission elimination (Franco et al., 2024).

Hopes are now shifting towards new technologies based on more accurate TgsGP detection or, even better, the identification of new *Tbg*1 specific targets. Further evaluations of these new formats and targets are required, particularly for the detection of *Tbg*1 in animals and tsetse flies. In the meantime, we recommend performing the PCRs in triplicate and sequencing the amplification products in the event of a positive result to verify if they effectively correspond to *Tbg*1.

## Data, scripts, code, and supplementary information availability

All data are available in Supplementary Material 2.

## CRediT authorship contribution statement

Adeline Ségard: conceptualization, data curation, formal analysis, investigation, methodology, writing – original draft, writing – review and editing; Roger-Junior Eloiflin: formal analysis, software, writing – review and editing; Paola Juban: writing – review and editing; Bruno Bucheton: writing – review and editing; Jean-Mathieu Bart: conceptualization, writing – review and editing; Veerle Lejon: writing – review and editing; Sophie Ravel: conceptualization, supervision, validation, writing – review and editing; Vincent Jamonneau: conceptualization, supervision, validation, writing – review and editing

