## Supplementary_material_1 for "PCR protocols targeting the *Trypanosoma gambiense*-specific glycoprotein gene: tools to be used with caution"

### Slide 1
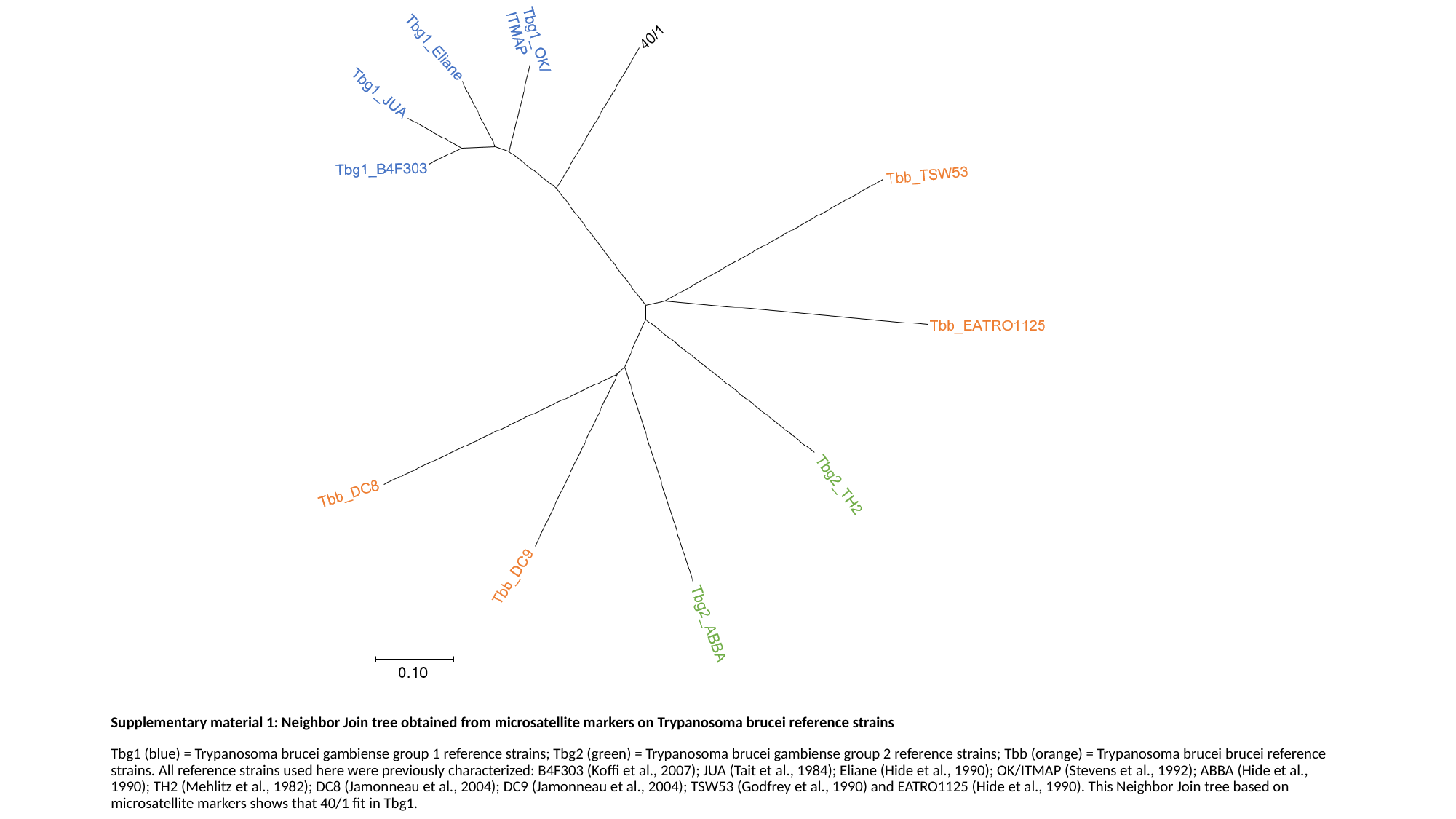

Supplementary material 1: Neighbor Join tree obtained from microsatellite markers on Trypanosoma brucei reference strains
Tbg1 (blue) = Trypanosoma brucei gambiense group 1 reference strains; Tbg2 (green) = Trypanosoma brucei gambiense group 2 reference strains; Tbb (orange) = Trypanosoma brucei brucei reference strains. All reference strains used here were previously characterized: B4F303 (Koffi et al., 2007); JUA (Tait et al., 1984); Eliane (Hide et al., 1990); OK/ITMAP (Stevens et al., 1992); ABBA (Hide et al., 1990); TH2 (Mehlitz et al., 1982); DC8 (Jamonneau et al., 2004); DC9 (Jamonneau et al., 2004); TSW53 (Godfrey et al., 1990) and EATRO1125 (Hide et al., 1990). This Neighbor Join tree based on microsatellite markers shows that 40/1 fit in Tbg1.
