## Supplementary_material_3 for "PCR protocols targeting the *Trypanosoma gambiense*-specific glycoprotein gene: tools to be used with caution"

### Slide 1
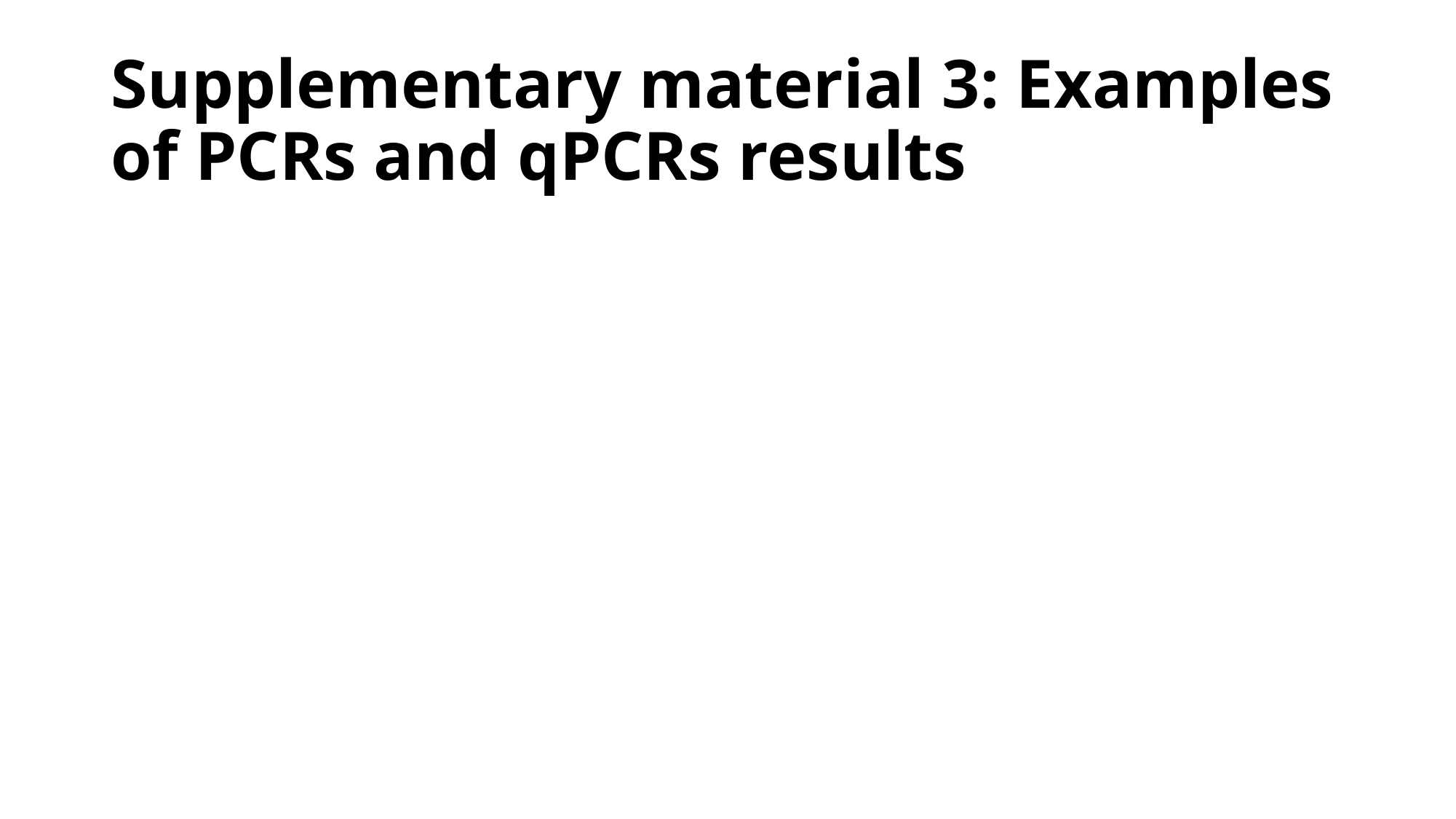

#### Supplementary material 3: Examples of PCRs and qPCRs results

### Slide 2
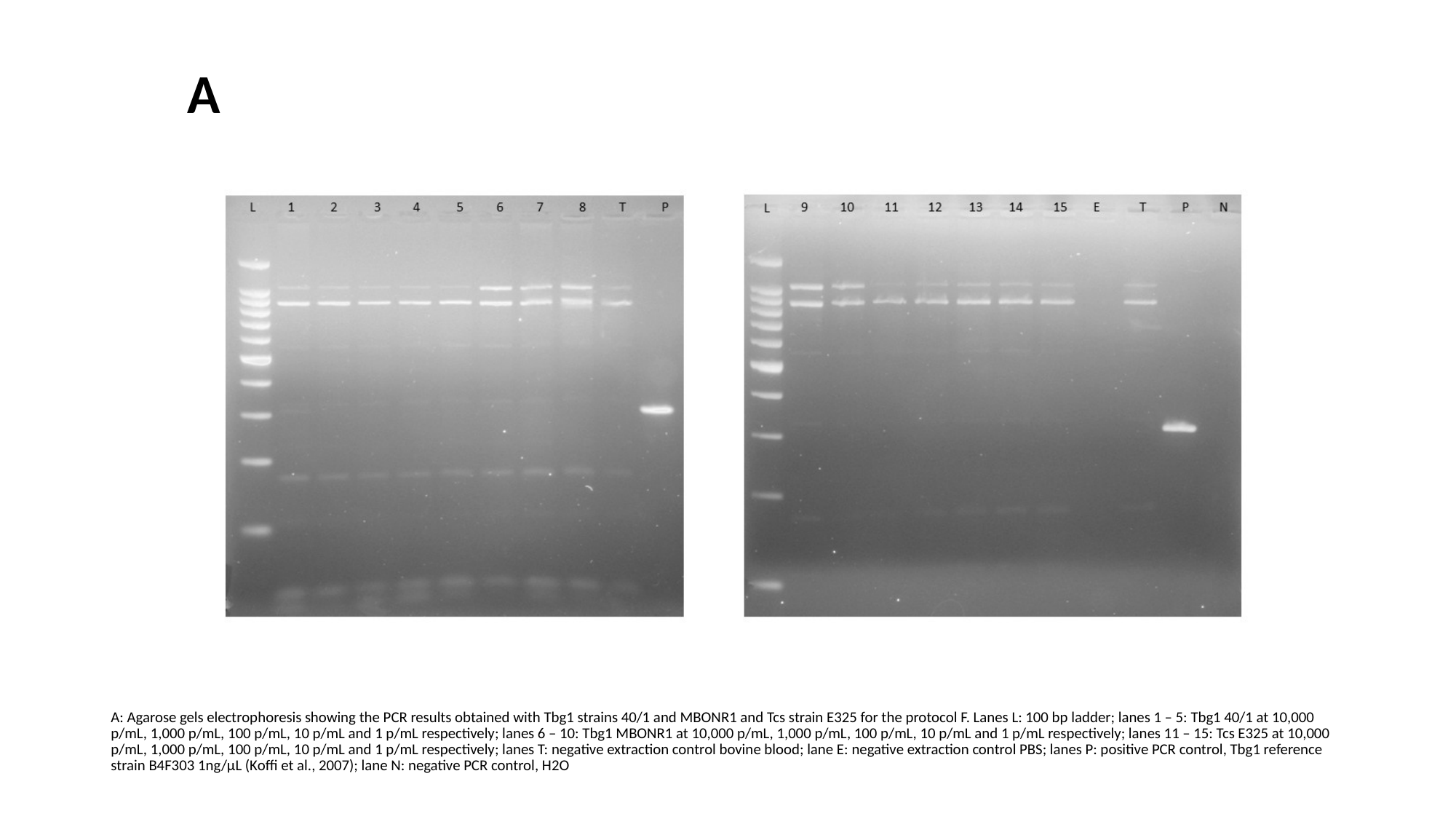

A
A: Agarose gels electrophoresis showing the PCR results obtained with Tbg1 strains 40/1 and MBONR1 and Tcs strain E325 for the protocol F. Lanes L: 100 bp ladder; lanes 1 – 5: Tbg1 40/1 at 10,000 p/mL, 1,000 p/mL, 100 p/mL, 10 p/mL and 1 p/mL respectively; lanes 6 – 10: Tbg1 MBONR1 at 10,000 p/mL, 1,000 p/mL, 100 p/mL, 10 p/mL and 1 p/mL respectively; lanes 11 – 15: Tcs E325 at 10,000 p/mL, 1,000 p/mL, 100 p/mL, 10 p/mL and 1 p/mL respectively; lanes T: negative extraction control bovine blood; lane E: negative extraction control PBS; lanes P: positive PCR control, Tbg1 reference strain B4F303 1ng/µL (Koffi et al., 2007); lane N: negative PCR control, H2O

### Slide 3
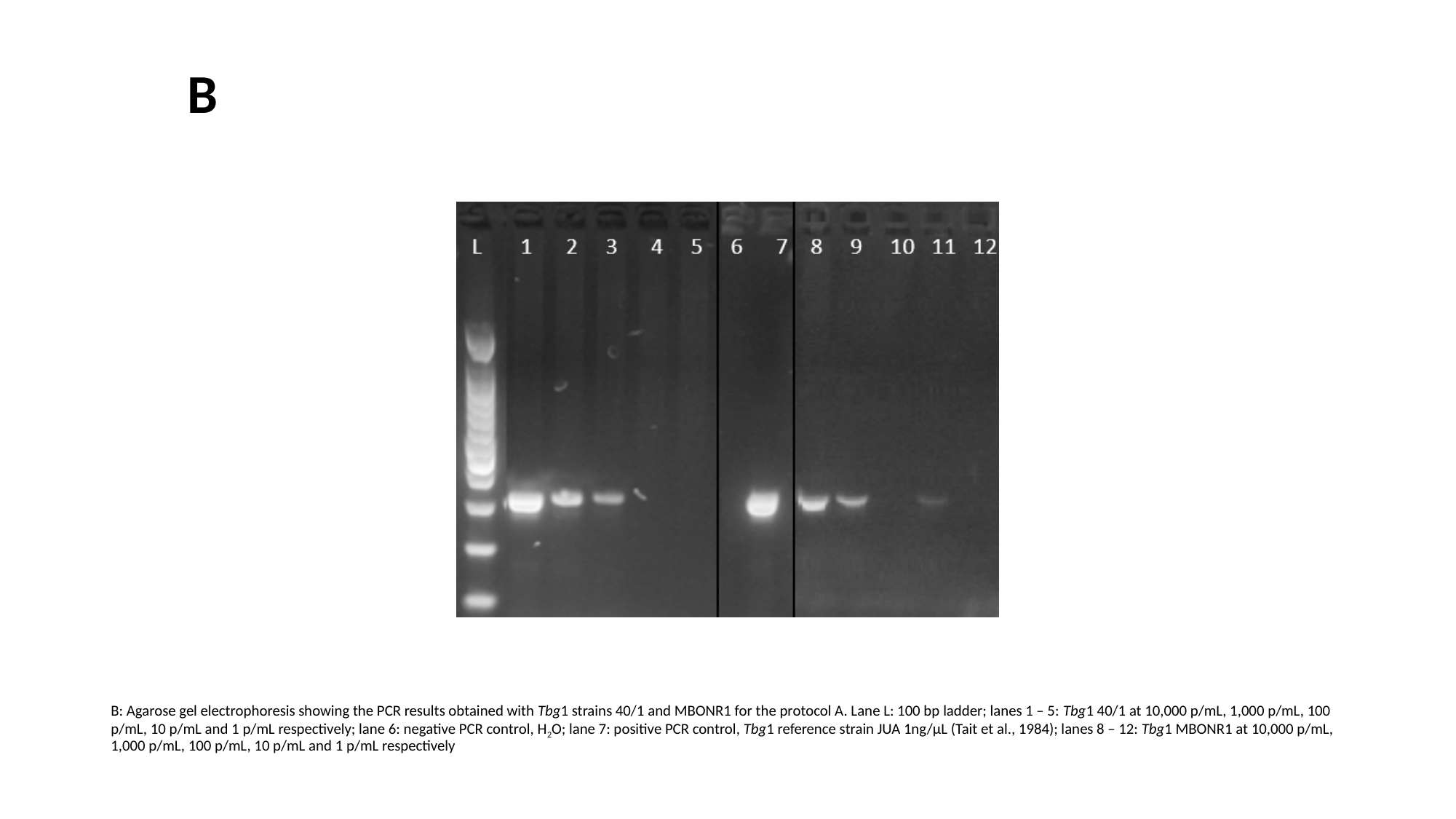

B
B: Agarose gel electrophoresis showing the PCR results obtained with Tbg1 strains 40/1 and MBONR1 for the protocol A. Lane L: 100 bp ladder; lanes 1 – 5: Tbg1 40/1 at 10,000 p/mL, 1,000 p/mL, 100 p/mL, 10 p/mL and 1 p/mL respectively; lane 6: negative PCR control, H_2_O; lane 7: positive PCR control, Tbg1 reference strain JUA 1ng/µL (Tait et al., 1984); lanes 8 – 12: Tbg1 MBONR1 at 10,000 p/mL, 1,000 p/mL, 100 p/mL, 10 p/mL and 1 p/mL respectively

### Slide 4
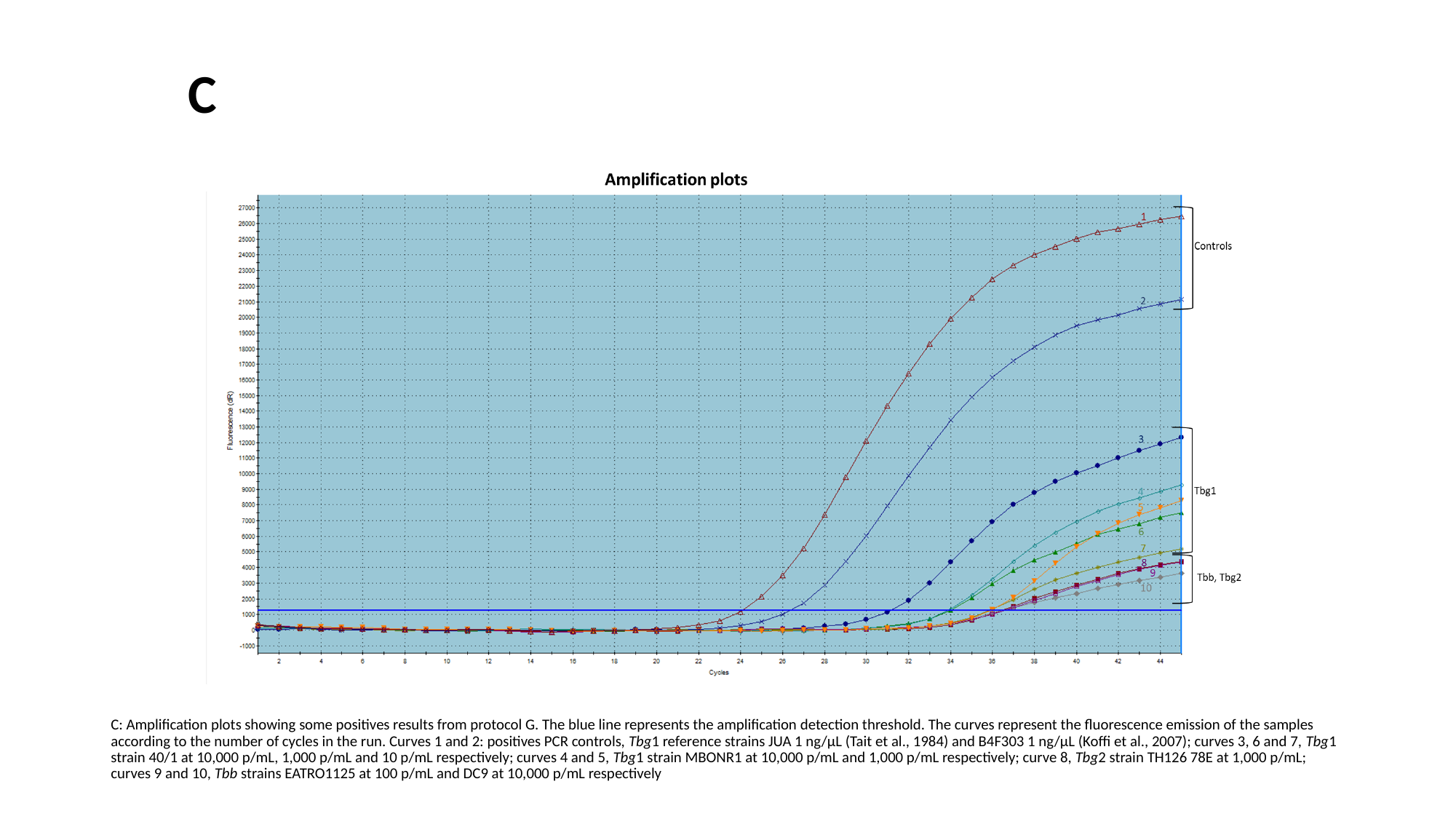

C
C: Amplification plots showing some positives results from protocol G. The blue line represents the amplification detection threshold. The curves represent the fluorescence emission of the samples according to the number of cycles in the run. Curves 1 and 2: positives PCR controls, Tbg1 reference strains JUA 1 ng/µL (Tait et al., 1984) and B4F303 1 ng/µL (Koffi et al., 2007); curves 3, 6 and 7, Tbg1 strain 40/1 at 10,000 p/mL, 1,000 p/mL and 10 p/mL respectively; curves 4 and 5, Tbg1 strain MBONR1 at 10,000 p/mL and 1,000 p/mL respectively; curve 8, Tbg2 strain TH126 78E at 1,000 p/mL; curves 9 and 10, Tbb strains EATRO1125 at 100 p/mL and DC9 at 10,000 p/mL respectively

### Slide 5
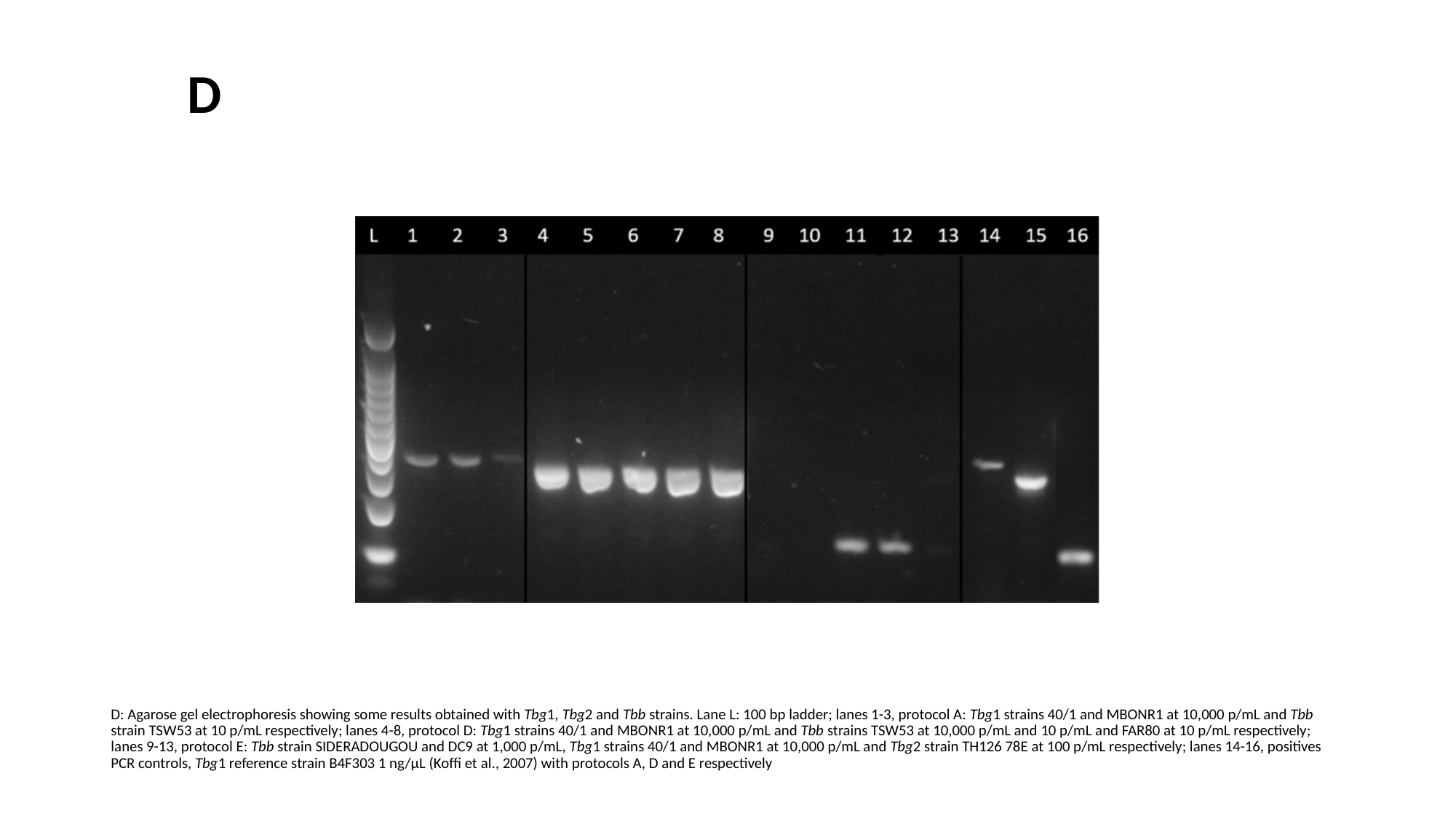

D
D: Agarose gel electrophoresis showing some results obtained with Tbg1, Tbg2 and Tbb strains. Lane L: 100 bp ladder; lanes 1-3, protocol A: Tbg1 strains 40/1 and MBONR1 at 10,000 p/mL and Tbb strain TSW53 at 10 p/mL respectively; lanes 4-8, protocol D: Tbg1 strains 40/1 and MBONR1 at 10,000 p/mL and Tbb strains TSW53 at 10,000 p/mL and 10 p/mL and FAR80 at 10 p/mL respectively; lanes 9-13, protocol E: Tbb strain SIDERADOUGOU and DC9 at 1,000 p/mL, Tbg1 strains 40/1 and MBONR1 at 10,000 p/mL and Tbg2 strain TH126 78E at 100 p/mL respectively; lanes 14-16, positives PCR controls, Tbg1 reference strain B4F303 1 ng/µL (Koffi et al., 2007) with protocols A, D and E respectively
