## Supplementary_material_4 for "PCR protocols targeting the *Trypanosoma gambiense*-specific glycoprotein gene: tools to be used with caution"

### Slide 1
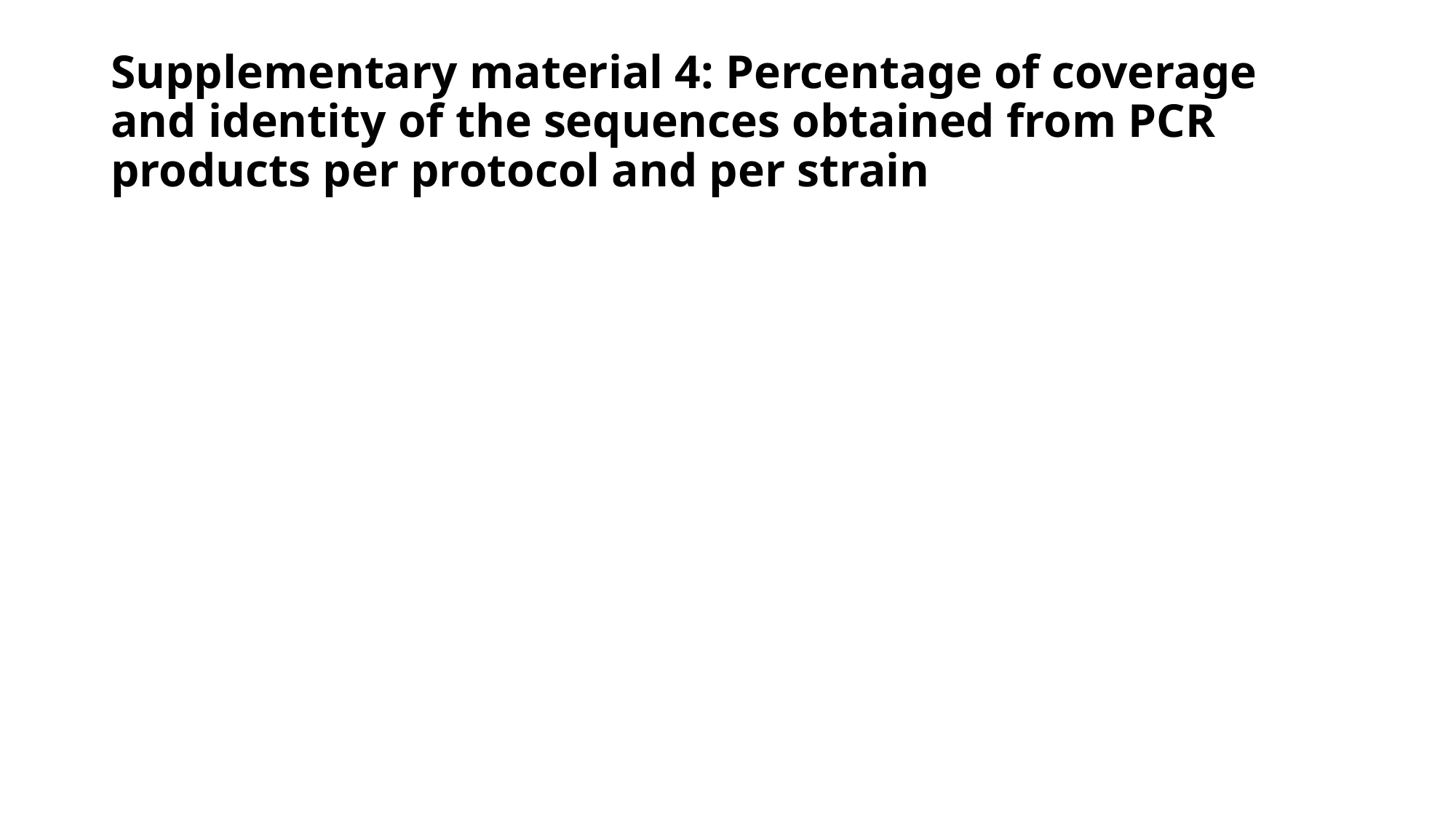

#### Supplementary material 4: Percentage of coverage and identity of the sequences obtained from PCR products per protocol and per strain

### Slide 2
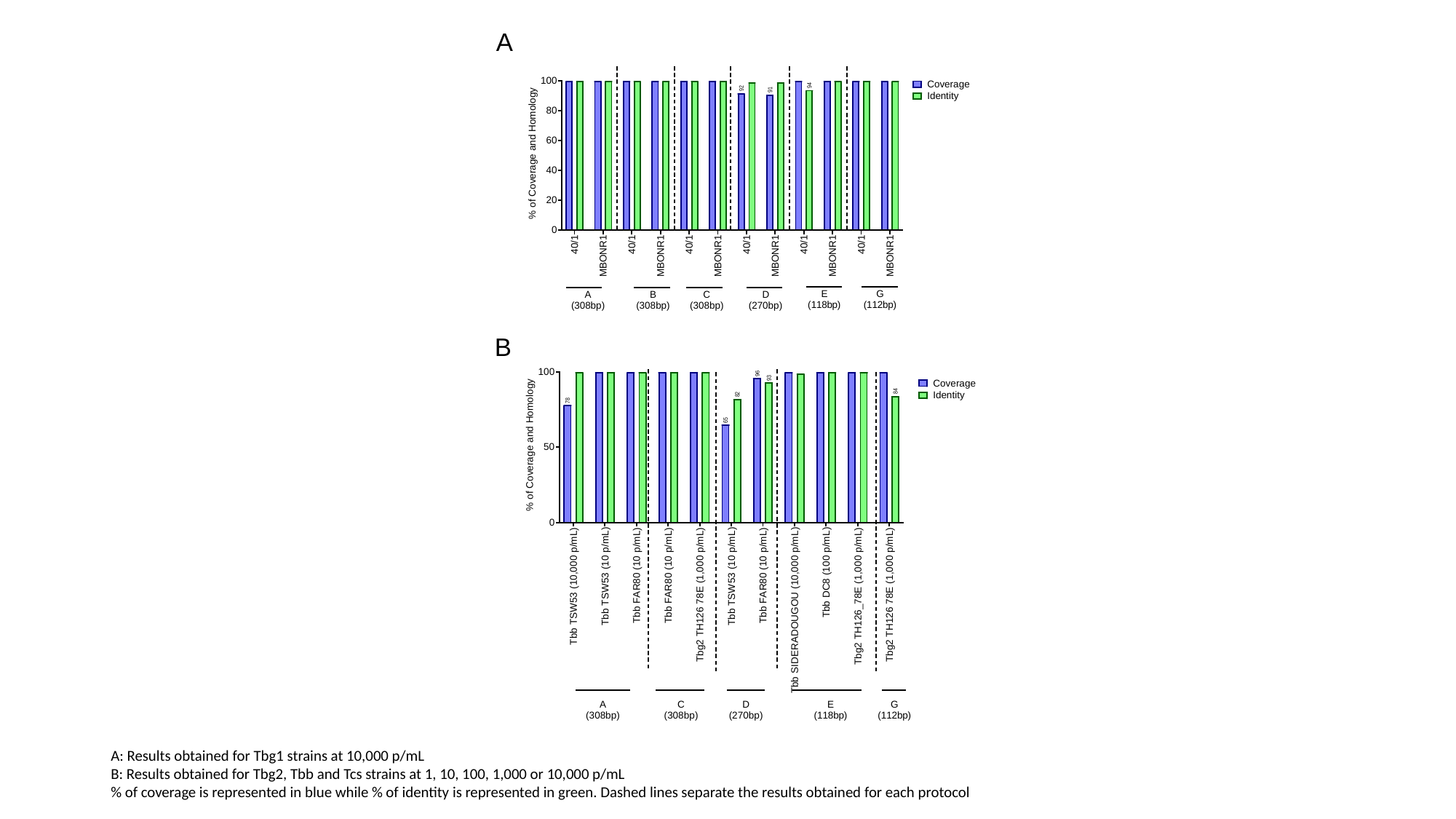

A: Results obtained for Tbg1 strains at 10,000 p/mL
B: Results obtained for Tbg2, Tbb and Tcs strains at 1, 10, 100, 1,000 or 10,000 p/mL
% of coverage is represented in blue while % of identity is represented in green. Dashed lines separate the results obtained for each protocol
