## Supplementary_material_5 for "PCR protocols targeting the *Trypanosoma gambiense*-specific glycoprotein gene: tools to be used with caution"

### Slide 1
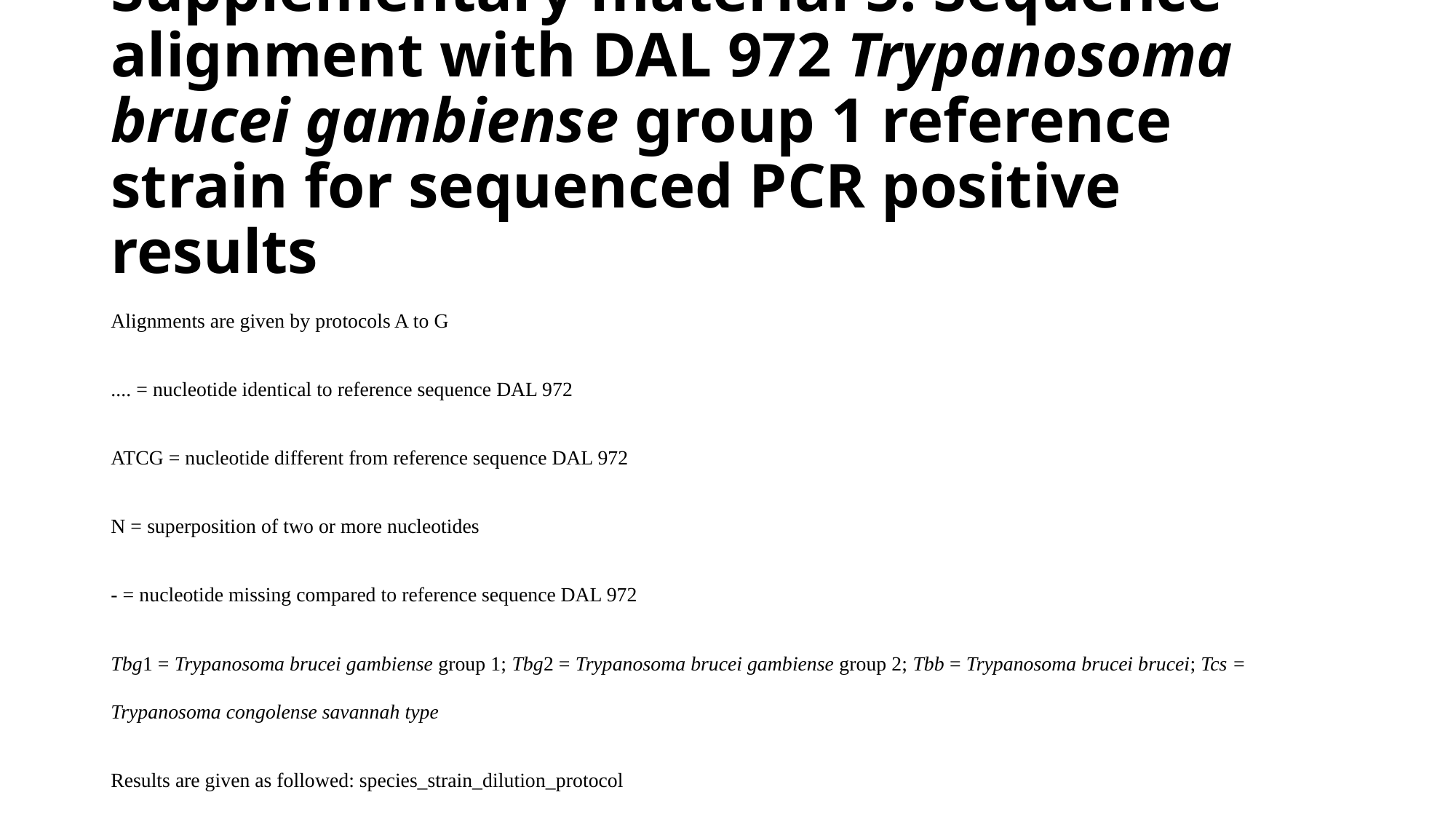

#### Supplementary material 5: Sequence alignment with DAL 972 Trypanosoma brucei gambiense group 1 reference strain for sequenced PCR positive results
Alignments are given by protocols A to G
.... = nucleotide identical to reference sequence DAL 972
ATCG = nucleotide different from reference sequence DAL 972
N = superposition of two or more nucleotides
- = nucleotide missing compared to reference sequence DAL 972
Tbg1 = Trypanosoma brucei gambiense group 1; Tbg2 = Trypanosoma brucei gambiense group 2; Tbb = Trypanosoma brucei brucei; Tcs = Trypanosoma congolense savannah type
Results are given as followed: species_strain_dilution_protocol

### Slide 2
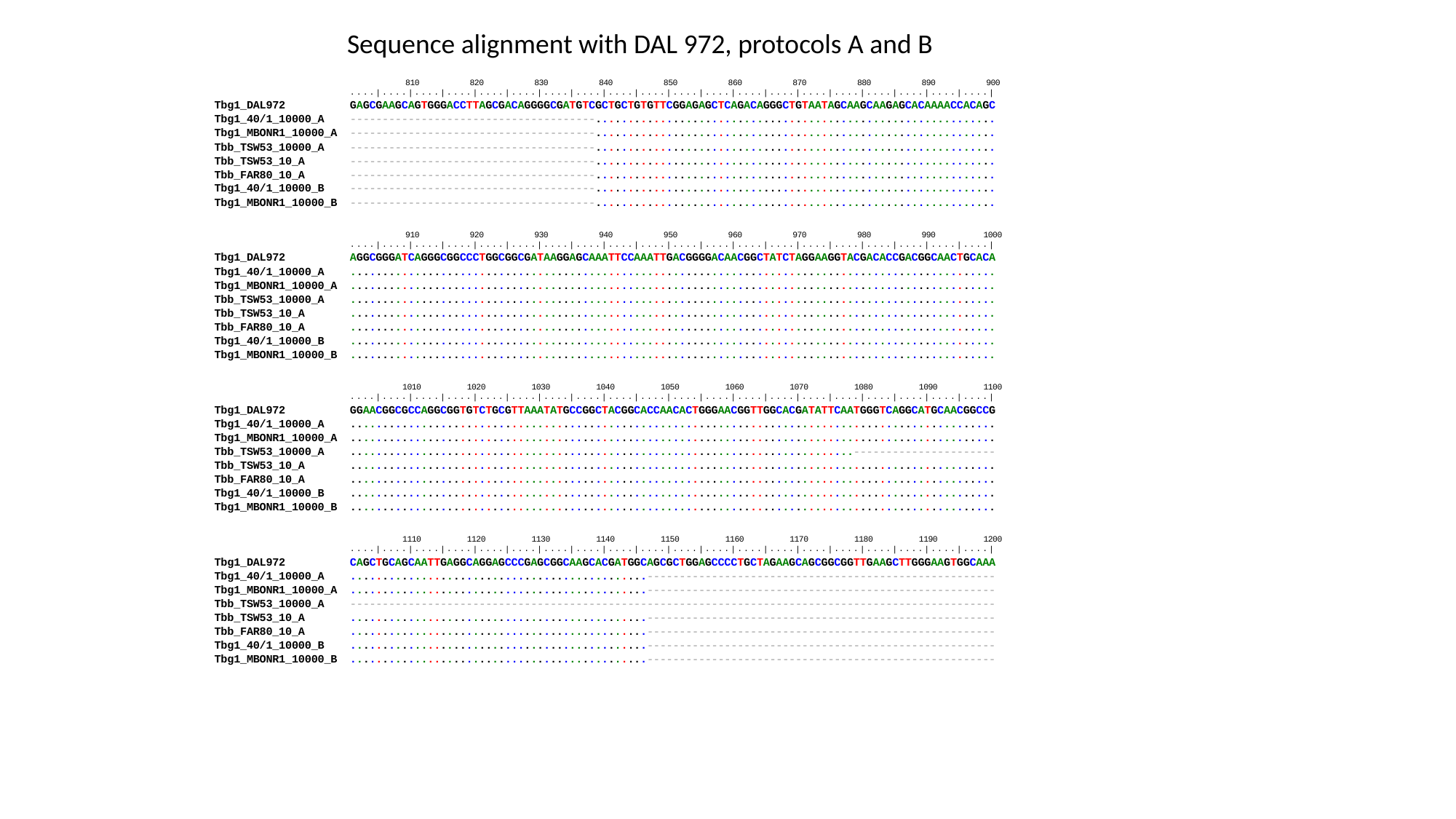

Sequence alignment with DAL 972, protocols A and B

### Slide 3
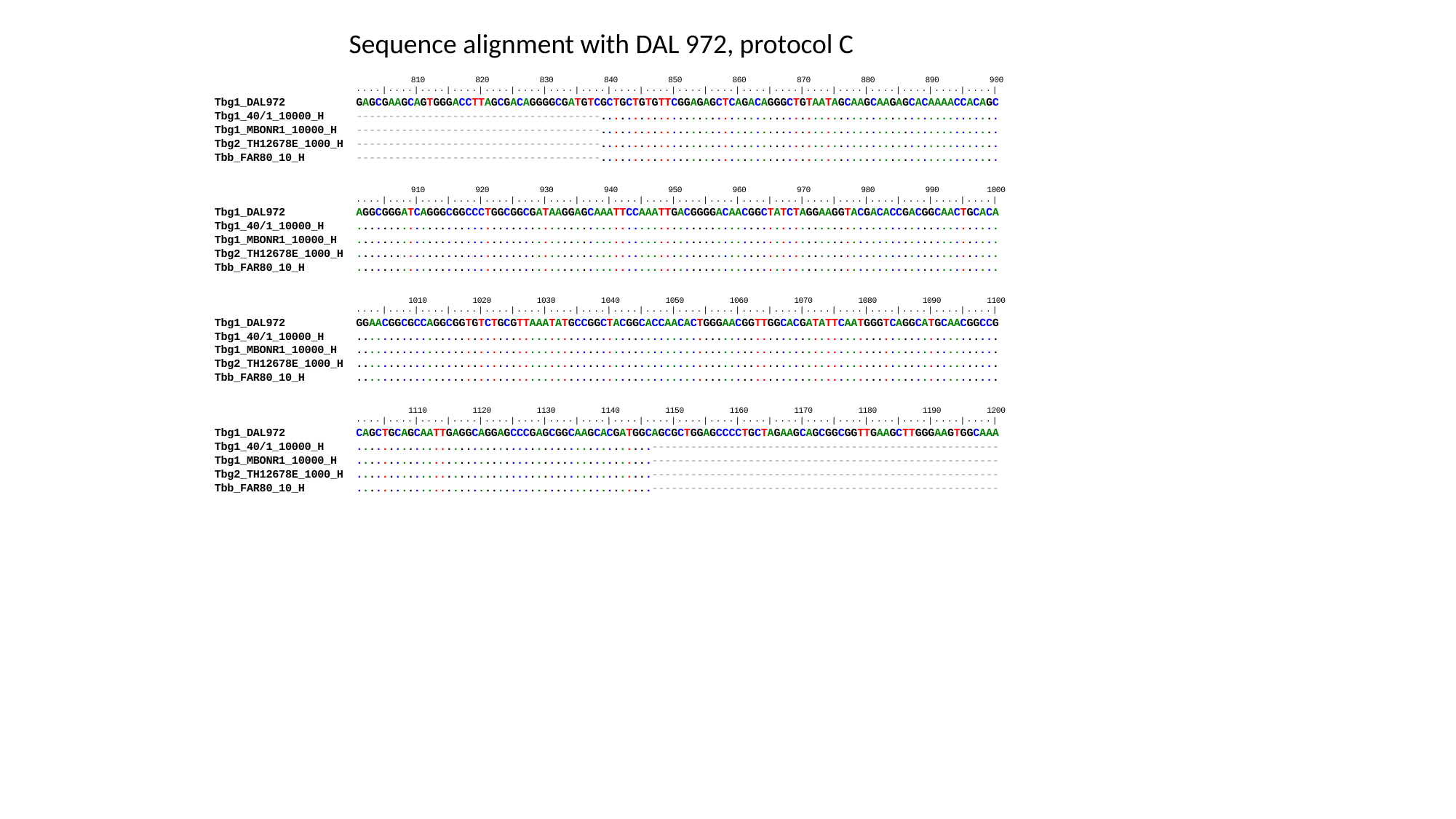

Sequence alignment with DAL 972, protocol C

### Slide 4
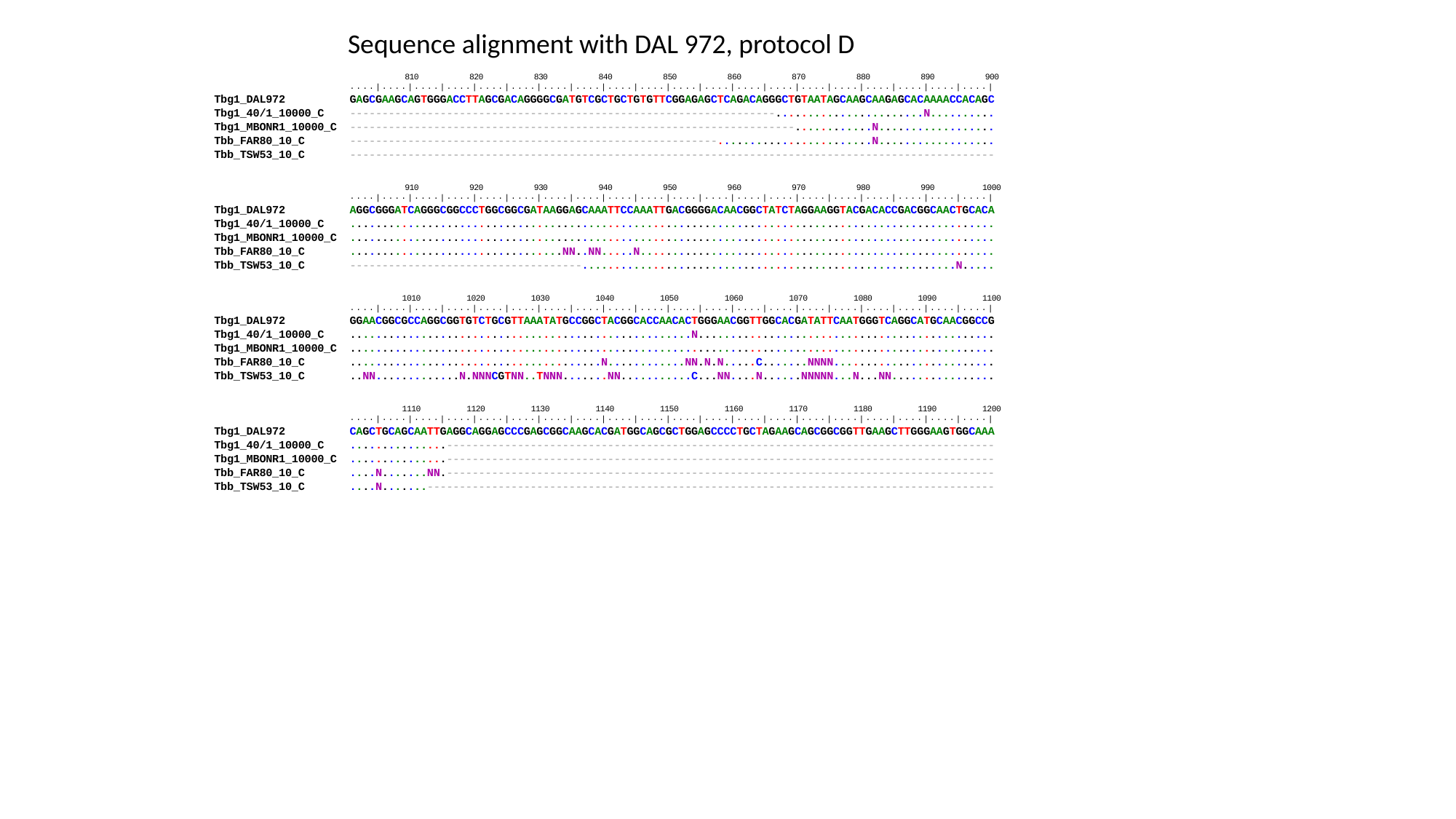

Sequence alignment with DAL 972, protocol D

### Slide 5
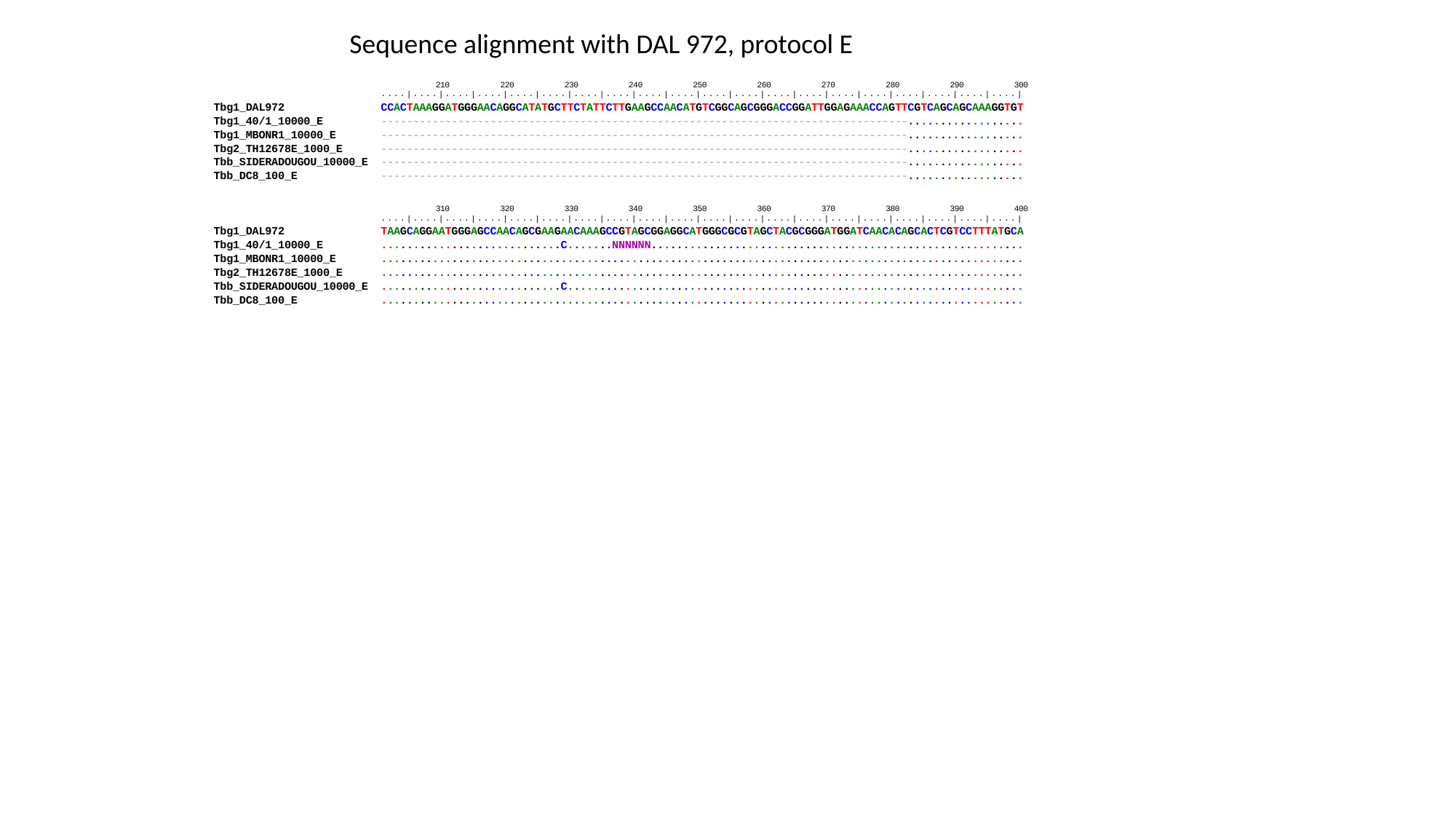

Sequence alignment with DAL 972, protocol E

### Slide 6
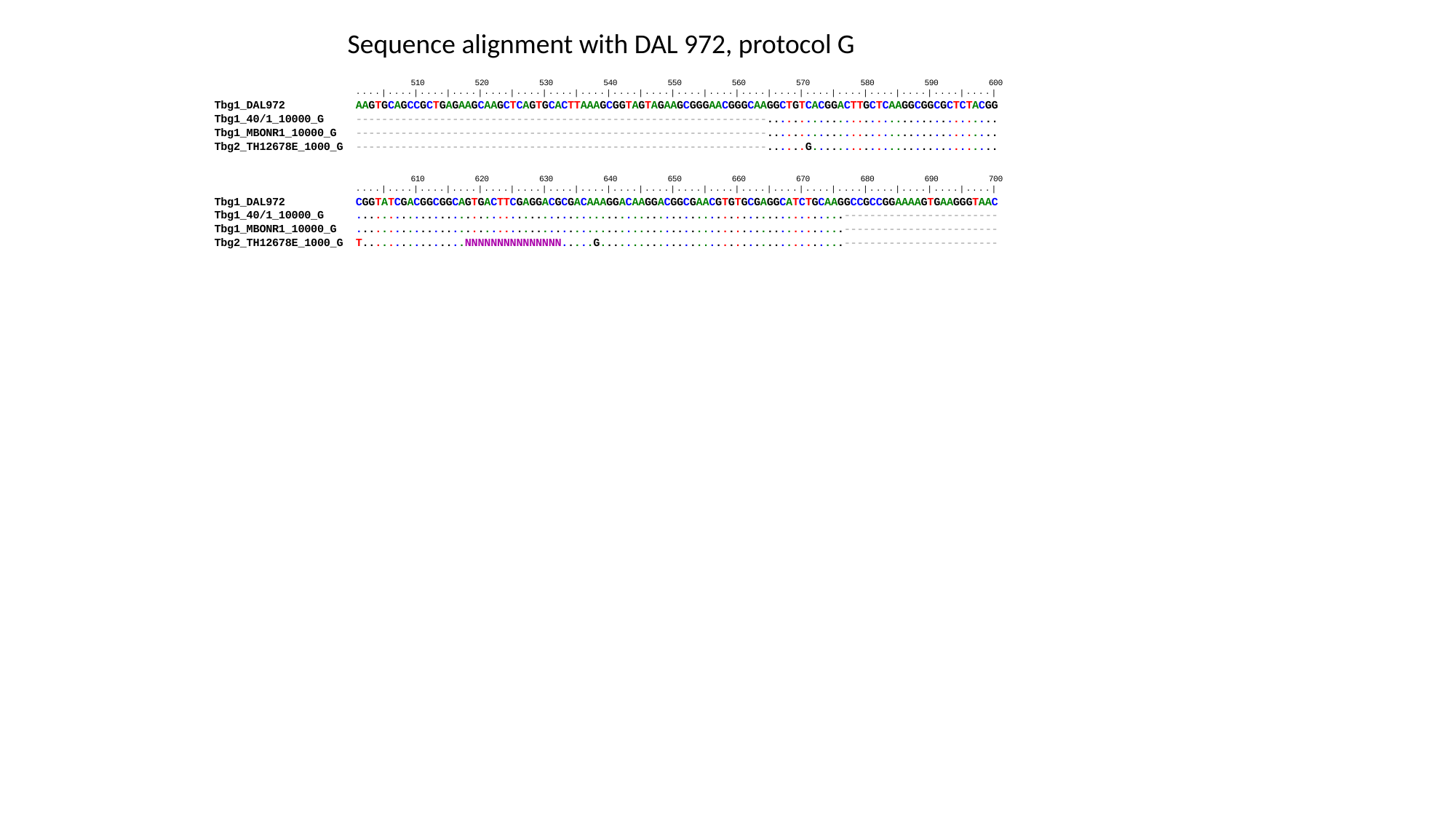

Sequence alignment with DAL 972, protocol G
