## Supplementary_material_6 for "PCR protocols targeting the *Trypanosoma gambiense*-specific glycoprotein gene: tools to be used with caution"

### Slide 1
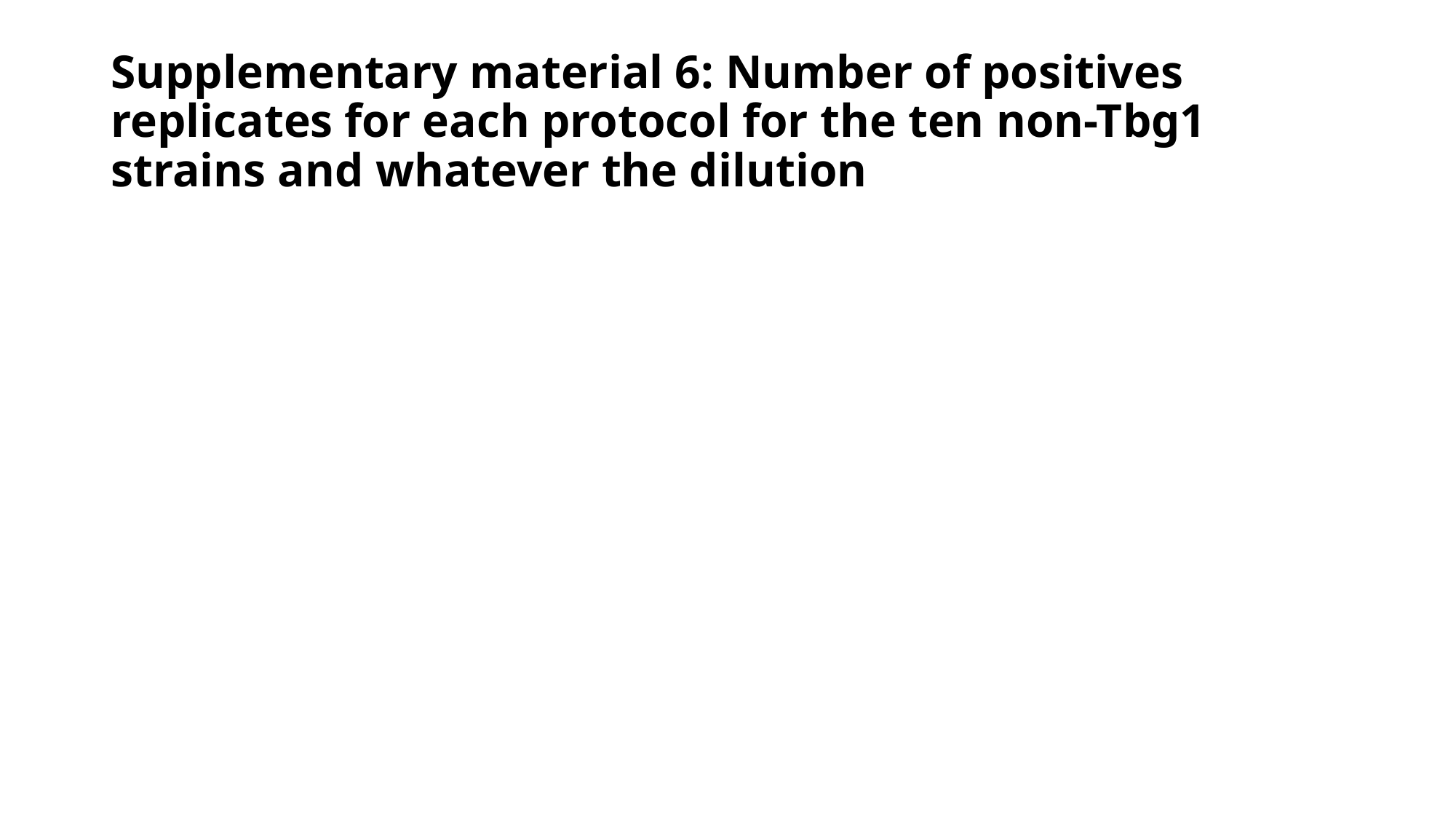

#### Supplementary material 6: Number of positives replicates for each protocol for the ten non-Tbg1 strains and whatever the dilution

### Slide 2
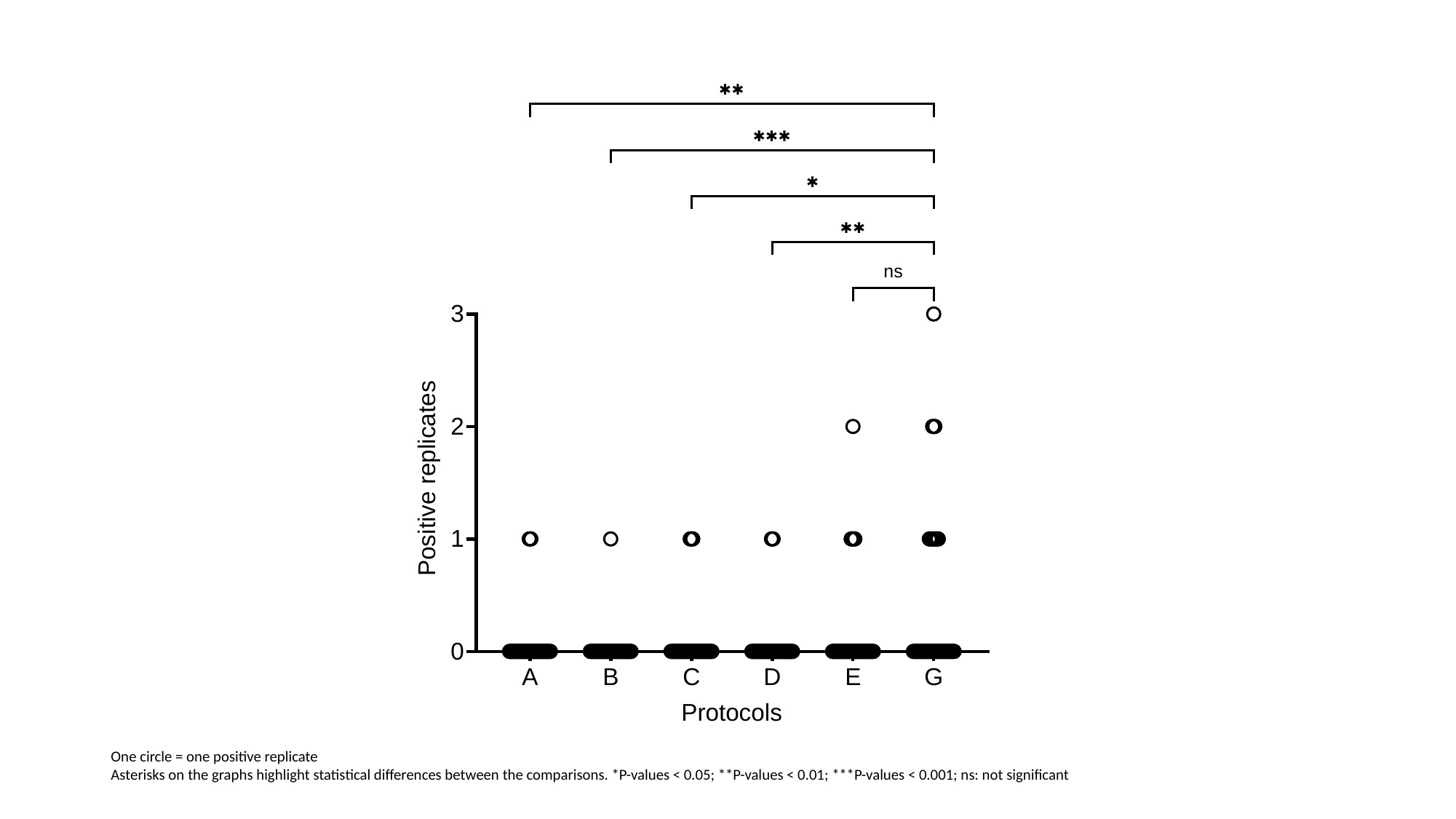

One circle = one positive replicate
Asterisks on the graphs highlight statistical differences between the comparisons. *P-values < 0.05; **P-values < 0.01; ***P-values < 0.001; ns: not significant
